# Developmental heterogeneity and leptomeningeal niche interactions in medulloblastoma: Links to spatial organization and chemotherapy response

**DOI:** 10.64898/2026.12.15.773993

**Authors:** Leyre Jimenez Garcia, Amy C. Gross, Lindsay N. Ryan, Krish A. Patel, Annika M. Albrecht, Resham R. Gholap, Matthew V. Cannon, Ryan D. Roberts, James B. Reinecke

## Abstract

**Background:** Leptomeningeal dissemination is a high-risk feature at medulloblastoma diagnosis, and long-term survival after disseminated relapse is uncommon in patients previously treated with craniospinal irradiation. Primary Group 3 and Group 4 tumors span a continuum of rhombic lip–associated developmental states, but it remains unclear whether this diversity is reflected in how tumor cells interact with the meninges and organize into metastatic lesions. We examined how developmental programs respond to meningeal cues and whether the spatial organization of tumor cells within this niche is associated with acute chemotherapy response.

**Methods:** We profiled four Group 3/Group 4 medulloblastoma models by single-cell RNA sequencing in monoculture and after co-culture with human meningeal cells. We combined developmental-reference scoring and pathway analysis with defined extracellular-matrix (ECM) assays, spatial immunofluorescence, and acute chemotherapy experiments.

**Results:** Models occupied distinct but overlapping positions along Group 3/Group 4 transcriptional and developmental continua. Meningeal co-culture was associated with model-dependent shifts in developmental-program enrichment. Developmental cell states were spatially organized with cells adherent to meningeal ECM demonstrating decreased expression of neuronal protein synaptophysin *in vitro* and *in vivo*. After cisplatin exposure *in vitro*, ECM-associated cells demonstrated less cleaved caspase-3 positivity than nodular cells. In mice, tumor cells closely approximated to pial ECM remained after chemotherapy.

**Conclusions:** In preclinical medulloblastoma models, metastatic architecture reflects the spatial organization of developmental states within the leptomeningeal niche relative to the meningeal ECM. Cells associated with ECM demonstrated reduced expression of neuronal proteins and altered acute chemotherapy response.

**Key points:**

- Group 3 and Group 4 models span an overlapping developmental continuum.
- Developmental responses to meningeal cues vary across models.
- Spatial organization is linked to neuronal features and acute chemotherapy response.

**Importance of the Study:** Developmental heterogeneity is well described in primary medulloblastoma, but how it is reflected in leptomeningeal metastases is less clear. Across preclinical Group 3 and Group 4 models, developmental programs responded differently to meningeal co-culture. Within individual models, matrix-associated and nodular regions differed in neuronal-marker expression, and acute apoptosis after cisplatin varied with local tumor-cell organization. These findings connect the developmental biology of medulloblastoma to how tumor cells grow in the leptomeningeal niche. They also motivate assessing where residual tumor cells are located, alongside how much disease remains, when evaluating treatments for leptomeningeal metastasis.

**Lay summary:** Medulloblastoma is a brain tumor that mainly affects children and young adults. It is harder to treat when it spreads to the lining around the brain and spinal cord. In laboratory models, tumor cells showed a range of features seen during brain development. These features changed in different ways when tumor cells grew alongside cells from that lining. Tumor cells growing in thin layers showed fewer nerve-cell features. After chemotherapy, loosely arranged cells showed fewer early signs of dying than cells in tight clusters. How tumor cells grow after spreading may help explain differences in treatment response.

## Introduction

Medulloblastoma is an aggressive embryonal brain tumor composed of four molecular subgroups: WNT, SHH, Group 3 and Group 4 [1–5]. While modern surgical, radiation, and chemotherapy approaches have improved overall survival, outcomes for medulloblastoma continue to hinge almost exclusively on the development of metastatic disease [6–10]. Medulloblastoma rarely metastasizes outside the central nervous system (CNS) and displays a profound organotropism for the leptomeninges, the stromal covering of the brain and spinal cord [11]. The mechanisms that enable disseminated tumor cells to colonize and persist within this anatomically and compositionally distinct compartment remain incompletely understood, limiting the development of metastasis-directed therapies.

Leptomeningeal dissemination is morphologically heterogeneous. Like other cancers involving the leptomeninges, disseminated medulloblastoma cells may exist as free or loosely associated tumor-cell clusters within the cerebrospinal fluid or establish adherent metastatic deposits along pial and arachnoid surfaces [12–15]. Adherent metastases assume two common characteristic architectures: discrete nodular masses or diffuse laminar sheets coating the leptomeningeal surface. These patterns are not randomly distributed across medulloblastoma subgroups. Group 3 and Group 4 tumors, which are more likely to present with or recur with leptomeningeal metastasis than WNT or SHH tumors, demonstrate biases in metastatic morphology [8, 9]. Retrospective analyses suggest that Group 3 metastases more frequently display laminar growth, whereas Group 4 tumors often manifest as nodular lesions [16, 17]. Importantly, however, these associations are not absolute, and mixed or heterogeneous metastatic patterns can occur within individual patients. Whether laminar and nodular architectures represent discrete metastatic identities or positions along a broader spectrum of tumor-cell states remains unknown.

This question is particularly relevant to Group 3 and Group 4 medulloblastoma. Recent high-resolution molecular studies have revealed that Group 3 and Group 4 medulloblastomas exist along a developmental and transcriptional continuum composed of multiple intermediate states [18–22]. Tumors toward the Group 4 end of this continuum are enriched for neuronal differentiation programs, whereas Group 3 tumors resemble less differentiated, earlier rhombic lip progenitor transcriptional states [19]. The parallel between developmental and metastatic architectural heterogeneity raises the possibility that the morphology of leptomeningeal disease may provide a spatially visible readout of underlying tumor-cell state.

Directly interrogating the cellular programs underlying human leptomeningeal metastasis has been challenging due to the anatomical constraints of the leptomeninges and the limited availability of patient tissue [23–28]. Similarly, while preclinical mouse models utilizing orthotopic xenografts or genetically engineered models have been invaluable for studying primary tumor biology, the rapid progression of intracranial tumors and the miniaturized anatomy of murine leptomeninges limits the study of tumor cell states adopted in the leptomeninges. To address these limitations, we previously developed reductionist *in vitro* systems that recapitulated laminar and nodular metastatic morphologies [29]. These findings established an experimental framework for asking what these architectures represent at the cell biology level but did not resolve whether they correspond to distinct or plastic tumor-cell states.

Here, we integrate single-cell transcriptomics with tumor–meningeal coculture, defined extracellular-matrix models, spatial analysis of spontaneous metastases, and chemotherapy-response assays to determine what leptomeningeal architecture reports about underlying tumor-cell biology. We find that architecture-biased Group 3/Group 4 medulloblastoma models occupy distinct but overlapping transcriptional and developmental states and undergo model-dependent remodeling following exposure to the meningeal microenvironment. Shared extracellular-matrix-associated responses are implemented through different spatial organizations of tumor–matrix and tumor–cell interactions. Direct matrix engagement is further associated with reduced neuronal differentiation-associated features and heterogeneous acute chemotherapy responses. Together, these findings reveal developmental heterogeneity and model-dependent transcriptional responses to meningeal exposure, while identifying spatial associations between extracellular matrix engagement, neuronal differentiation-associated features, and acute chemotherapy susceptibility in leptomeningeal disease.

## Materials and Methods

### Regulatory approval and oversight

All animal studies carried out in this study were done with the approval of the Institutional Animal Care and Use Committee of the Research Institute at Nationwide Children’s Hospital (IACUC protocol AR15-00022) prior to conducting experiments. All *in vivo* experiments were performed with CB17-SCID mice [CB17SC scid − / − ; RRID: IMSR_TAC:cb17sc].

### Animal studies

#### Spontaneous Leptomeningeal Metastasis Model

6–8-week-old mice were anesthetized with isoflurane and placed in a stereotaxic apparatus (Kopf Instruments, Model 940). Intracerebellar injections of 8 × 10^4 medulloblastoma cells in 3 µL of plain DMEM media were performed at 0.5 mm lateral, 2 mm posterior, and 2.5 mm deep relative to lambda. Post-operative care included analgesia and daily monitoring. Mice were euthanized at neurological or humane endpoints, defined by rapid weight loss, an enhanced body condition score of <9, and/or neurological signs including head tilt, seizures, or log rolling. Following euthanasia, tissues were collected and processed for histology.

#### Experimental metastasis and chemotherapy treatment

6–8-week-old mice were anesthetized with isoflurane and positioned in ventral recumbency with neck flexed approximately 45 degrees. The dura mater overlying the cisterna magna was visualized, and 2.5 × 10^4 medulloblastoma cells suspended in 3 µL of plain DMEM media were injected into the cerebrospinal fluid. Post-operative care included administration of analgesia and daily monitoring. Ten days following tumor cell inoculation, mice were randomized into three treatment groups: vehicle control, single dose 100 mg/kg cyclophosphamide, or single dose 4.5 mg/kg cisplatin. Mice were euthanized 7 days after treatment initiation. Following euthanasia, tissues were collected and processed for histology.

### Cell lines and cell-culture

Cell lines utilized in this manuscript were routinely authenticated with short tandem repeat profiling and mycoplasma testing (Laboratory Corporation of America). Human meningeal cells (HMC) (ScienCell Research Laboratories, Cat. #1400) are primary leptomeningeal cells derived from human donors and medulloblastoma cell lines (and their molecular sub-group) used in this study include: D425 (Group 3), MED-411FH (Group 3), MED-2112FH (Group 3), and CHLA-01-MED (Group 4). D425 Med (D425) cells (RRID: CVCL_1275) were obtained and cultured as previously described [29–32]. Medulloblastoma-leptomeningeal fibroblast co-culture and HMC-derived cell-free extracellular matrix (cf-ECM) were established as previously described [29].

For chemotherapy treatments, neurospheres were plated on cf-ECM for 48 hours. Media was removed and cells were treated with cisplatin (Selleckchem, Cat. #S1166) for an additional 72 hours and processed for immunofluorescence.

### Single-cell RNA sequencing and computational analysis

Single-cell suspensions were prepared from medulloblastoma neurospheres, human meningeal cells (HMCs), and tumor–HMC cocultures. Libraries were generated using the Chromium Single Cell 3′ system (10x Genomics; Reagent Kit v3.1), sequenced on an Illumina NovaSeq 6000, and processed using Cell Ranger v7 with alignment to the hg19 human reference genome. Nine sequencing libraries were imported into Seurat for downstream analysis as described in supplemental methods [33]. Detailed methodology for developmental continuum and transcriptional state analysis, gene set enrichment analysis, human metastasis samples, and bulk RNA transcriptional analysis are in supplemental methods.

### Histology, immunohistochemistry, and immunofluorescence

Mouse tissue collection, histological processing, immunostaining, and microscopy were performed as previously described [29]. Antibodies used in this study include rabbit anti-cleaved caspase 3 (CC3) (Cell Signaling Technologies-CST, 9664), goat anti-OTX2 (R&D Systems, AF1979), rabbit anti-synaptophysin (SYP) (Abcam, ab32127), or mouse anti-Phospho-tyrosine (pY) (CST, 9411). Species-appropriate Alexa Fluor-conjugated secondary antibodies and DAPI. Alexa Fluor-conjugated phalloidin was included where indicated to visualize filamentous actin. Samples were washed in phosphate-buffered saline and mounted using Fluoromount-G.

Fluorescence images were acquired using either a Crest X-Light V3 spinning-disk confocal system mounted on a Nikon Ti2-E inverted microscope and equipped with a Hamamatsu ORCA-Fusion camera, or a Zeiss LSM 800 laser-scanning confocal microscope. Images were acquired using 4×, 20×, or 40× air objectives, as appropriate. Hematoxylin and eosin-stained sections were digitized using an Aperio FL ScanScope with a 20× objective and reviewed using Aperio ImageScope software, version 12.4.3. Raw ND2 and CZI files were imported into Fiji/ImageJ for analysis. Display adjustments were applied uniformly to images within each comparison.

### Microscopy analysis

Image analysis was performed using Fiji/ImageJ [34]. Nuclear positions were identified from DAPI fluorescence images and used to calculate nearest-neighbor distances and local nuclear density. For each nuclear maximum, neighboring nuclei within a 20-µm radius were counted, with clustered and dispersed neighborhoods defined as having at least three or fewer than three neighbors, respectively. Cleaved caspase-3 (CC3) positivity was quantified using a 4-µm-radius circular region centered on each nuclear maximum, with positivity defined as at least 10% of the sampling region containing threshold-positive CC3 signal. Spatial organization and apoptosis were summarized at the independent experiment level rather than treating individual nuclei as biological replicates. Additional image-processing details are provided in the Supplementary Methods.

### Statistical analysis

Statistical analyses were performed using R with detailed procedures provided in the Supplementary Methods. Independent experimental units were defined according to the assay and study design. For *in vivo* chemotherapy experiments, mice were randomized prior to treatment. Sample size and statistical significance are described in figure legends.

## Results

### Architecture-biased models occupy distinct positions along the Group 3/Group 4 developmental continuum

Group 3 and Group 4 medulloblastomas exhibit substantial developmental and transcriptional heterogeneity, while laminar and nodular leptomeningeal architectures occur as biased rather than mutually exclusive patterns across Group3 and Group 4 tumors [16, 19–21]. Based on these observations, we hypothesized that leptomeningeal architectures may reflect an underlying spectrum of tumor-cell states (Figure 1A). Preclinical medulloblastoma D425, MED411, and MED2112, which are Group 3 MYC-amplified models, and CHLA-01-MED, a Group 4 model that over-expresses MYC, replicate the spectrum of leptomeningeal architectural diversity *in vivo* and in tumor–human meningeal cell coculture *in vitro* ([29], Figure 1B–C). Accordingly, we leveraged the reductionist tumor–meningeal coculture system coupled with single-cell RNA sequencing to define the tumor-cell states underlying this architectural heterogeneity.

**Figure 1.**
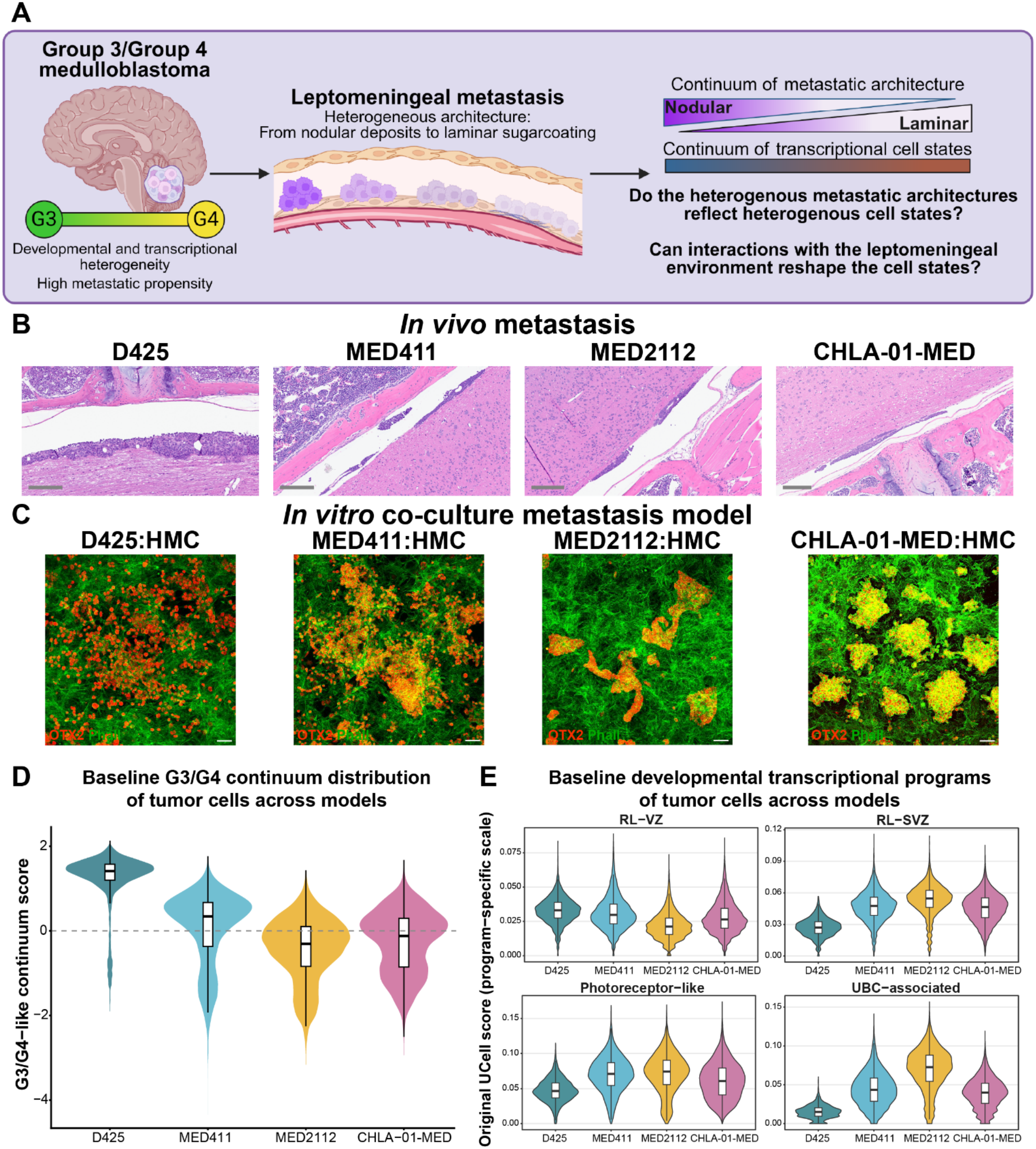
Medulloblastoma models exhibit overlapping Group 3/Group 4 and developmental programs. A) Schematic outlining proposed relationship between medulloblastoma subgroup, metastasis phenotype and developmental cell state and proposed rationale for study. Created in BioRender. Jimenez Garcia, L. (2026). B) Representative histological images of spontaneous spinal metastases across four medulloblastoma models demonstrating D425 and MED411 spread across the meningeal layer, while MED2112 and CHLA-01-MED predominantly form compact aggregates. Scale bar = 80 µm. C) Representative confocal images of tumor:meningeal co-cultures stained with phalloidin (green, actin cytoskeleton) and OTX2 (red) Laminar models such as D425 and MED411 diffuse throughout meningeal layer while nodular models MED2112 and CHLA-01-MED remain compact spheroids. Scale bar = 50 µm. D-E) Violin plots demonstrating location of individual models on Group 3/Group 4 transcriptional continuum and cerebellar development on a per-cell basis (see methods) n=1 single-cell transcriptomic library/sample. Embedded boxplots show the median and interquartile range of per-cell scores, with whiskers extending to the most extreme observations within 1.5 times the interquartile range.

Single cell transcriptomic libraries were derived from tumor cells cultured alone in suspension as neurospheres (baseline) and tumor-meningeal co-cultures. In total, 32,048 tumor cells across 8 samples passed quality control parameters (Supplemental Figure 1A-B, Supplemental Table 1). Tumor and stromal populations were distinguished using lineage-associated marker programs, yielding a tumor-only dataset for downstream analyses (Supplemental Figure 1C-D). We next used this dataset to ascertain the baseline cell state of each cell line with respect to the transcriptional and developmental continuum of Group 3/Group 4 medulloblastoma (Supplemental Tables 2). We assigned each tumor cell a continuum score based on previously annotated and statistically weighted Group 3/Group 4 transcriptional signatures [19]. Despite their shared classification as MYC-amplified Group 3 tumors, D425, MED411, and MED2112 showed marked inter– and intra-model variation (Figure 1E). Baseline median continuum scores were approximately +1.41 for D425, +0.34 for MED411, −0.31 for MED2112, and −0.12 for CHLA-01-MED. The overlap between model distributions indicated that their developmental identities were not mutually exclusive. We next utilized UCell to calculate developmental cell-state scores derived from previously published gene expression profiles of the human fetal cerebellum and medulloblastoma tumors [20, 22, 35, 36]. Across distinct scoring modalities, the models exhibited heterogeneous developmental transcriptional programs. Of the four Smith et al developmental programs, rhombic lip–ventricular zone (RL-VZ), rhombic lip–subventricular zone (RL-SVZ), photoreceptor-like, and unipolar brush cell (UBC)-associated, UBC-associated scoring was particularly pronounced in the nodular-biased models relative to laminar models (Figure 1F). Together, these findings demonstrate that medulloblastoma models exhibiting distinct metastatic architectural biases occupy different baseline positions along the Group 3/Group 4 transcriptional and developmental continuum, while retaining within-model heterogeneity. Nodular-biased models (MED2112 and CHLA-01-MED) demonstrate lower Group 3-like scores and higher scores associated with neuronal differentiation relative to laminar-biased models (D425 and MED411). We subsequently examined whether exposure to the meningeal microenvironment altered these baseline developmental transcriptional programs given suspected plasticity within the Group 3/Group 4 continuum.

### Leptomeningeal microenvironment induces model-dependent transcriptional shifts

For each model, baseline transcriptional space was defined using tumor cells cultured alone, and HMC coculture cells were projected into this fixed reference space. HMC exposure produced distinct patterns of transcriptional remodeling, with nodular-biased models demonstrating larger transcriptional shifts in co-culture relative to tumor alone (Supplemental Figure 2A-C, Supplemental Table 3).

We next examined whether these model-specific responses were accompanied by changes in developmental-continuum position. The differences in gene expression and median signed Group 3/Group 4 continuum scores between HMC and Alone conditions were +0.03 for D425, +0.33 for MED411, −0.50 for MED2112, and −0.69 for CHLA-01-MED (Figure 2A-B, Supplemental Table 3). Thus, D425 exhibited little net change in continuum position, whereas MED411 shifted toward the Group 3-like pole, and MED2112 and CHLA-01-MED shifted toward the Group 4-like pole. To further characterize developmental transcriptional remodeling, we compared the developmental gene-set UCell scores between baseline and HMC-exposed cells (Supplemental Figure 2D-G, Supplemental Table 3). Across developmental scoring strategies, nodular-biased models demonstrated increased UBC-associated gene expression while laminar-biased models had more modest changes in developmental transcriptional signatures (Figure 2C). Together, these findings demonstrate that meningeal exposure is associated with model-dependent transcriptional remodeling, including changes in transcriptional-continuum position and the relative enrichment of developmental gene-expression programs.

**Figure 2.**
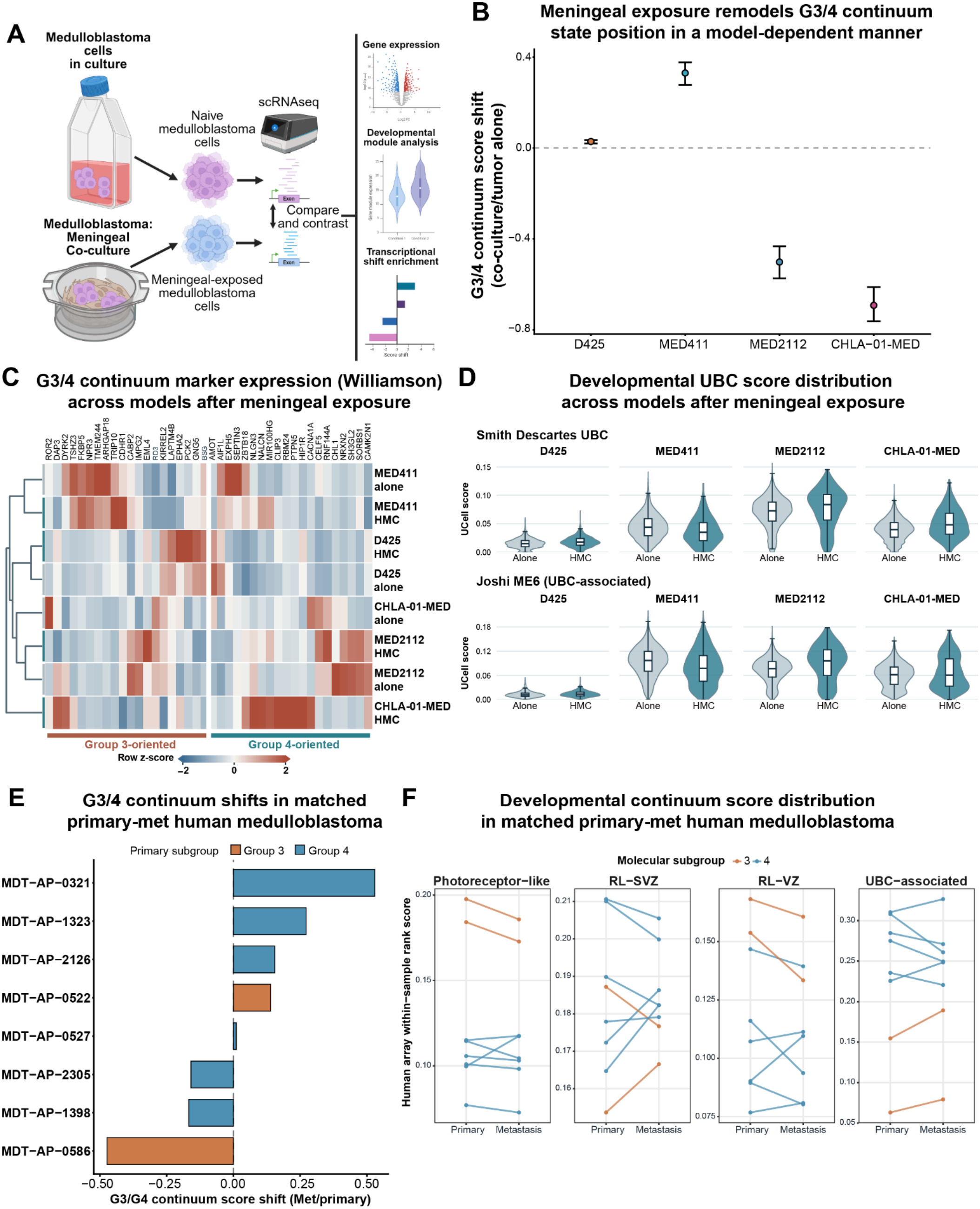
Developmental-program responses to meningeal exposure vary by model. A) Schematic illustrating experimental approach. Created in BioRender. Jimenez Garcia, L. (2026). B) Difference in median continuum scores between co-culture and tumor alone samples, error bars representing 2.5-97.5 percentiles derived from held-out analysis and resampling (n=1 library/sample). C) Heatmap demonstrating expression of 40 genes from continuum reference across each sample, selected by reference weights (Group 3 most positive, Group 4 most negative). D) Violin plots of individual models comparing developmental module scores in co-culture versus tumor alone. Embedded boxplots show the median and interquartile range of per-cell scores, with whiskers extending to the most extreme observations within 1.5 times the interquartile range. E-F) Group 3/Group 4 continuum and developmental-program scores in matched human primary and metastatic specimens from GSE63668. Bars show metastatic minus primary scores; connecting lines link specimens from the same patient.

Given the diffuse nature of leptomeningeal dissemination and the limited clinical indications for metastatic tissue sampling, human medulloblastoma metastases are rarely available for comprehensive molecular characterization. Although recent studies have elucidated the transcriptional and developmental heterogeneity of primary medulloblastoma, the extent to which these programs are preserved in metastatic disease remains incompletely understood [19–22, 35]. Previous analyses of matched primary and metastatic tumors demonstrated that molecular subgroup affiliation remains largely stable across compartments, including by DNA methylation and gene-expression profiling [28]. However, our observations in preclinical models suggested that meningeal exposure may influence developmental transcriptional programs without necessarily altering broader molecular subgroup identity. We therefore hypothesized that human metastases might exhibit changes in their relative position along the Group 3/Group 4 transcriptional continuum despite preservation of subgroup affiliation.

To explore this possibility, we reanalyzed published paired primary–metastasis medulloblastoma expression dataset GSE63668 [28]. Of nine expression-profiled patients, eight with Group 3 or Group 4 disease (two Group 3 and six Group 4; 19 eligible samples) were included in the paired analysis. The original weighted Group 3/Group 4 continuum ranking included 7,174 genes represented on the array (92.1% of the 7,793-gene cleaned signature; Supplemental Table 4). Patient-level metastatic-minus-primary continuum differences ranged from −0.47 to +0.53 standardized-score units, revealing substantial interpatient heterogeneity (Figure 2D). Among six Group 4 patients, three demonstrated shifts toward the Group 3-like pole (+0.15 to +0.53), two shifted toward the Group 4-like pole (approximately −0.16 to −0.17), and one exhibited minimal net change (+0.01). Among two Group 3 patients, one shifted toward the Group 4-like pole (−0.47), whereas the other demonstrated a modest Group 3-oriented shift (+0.14).

We next examined whether these differences were accompanied by changes in developmental transcriptional programs using the previously established Smith signatures. Within-sample gene-rank enrichment demonstrated heterogeneous metastatic changes without a uniform directional shift across patients (Figure 2E). Nevertheless, patient-level changes in the Smith UBC-associated and Joshi ME2 neuronal-associated programs were inversely correlated with changes in Williamson continuum position (Supplemental Figure 2H, Spearman ρ = −0.79 and −0.76, respectively). Thus, metastatic specimens exhibiting relatively greater Group 3-oriented transcriptional changes tended to demonstrate reduced enrichment of these neuronal-associated programs. Notably, individual metastases from the same patient could also differ: in one Group 4 case with two sampled metastases, continuum differences relative to the primary tumor were −0.20 and +0.22, yielding a near-zero patient-averaged difference.

These analyses suggest that human medulloblastoma metastases can exhibit heterogeneous transcriptional and developmental-program differences relative to matched primary tumors, even within largely preserved molecular subgroup classifications. Although limited by sample localization (all intracranial), bulk tissue composition, and the inability to distinguish tumor-intrinsic state changes from differences in cellular representation, these observations are compatible with the developmental heterogeneity and microenvironment-associated transcriptional remodeling identified in our preclinical models.

Collectively, we conclude that model-specific changes in continuum score and developmental-state composition after meningeal exposure support the capacity for microenvironment-associated transcriptional remodeling without requiring a change in molecular subgroup. We next examined which transcriptional pathway responses were shared across models and which were preferentially associated with laminar– or nodular-biased colonization.

### Meningeal interactions elicit shared and architecture-biased transcriptional programs associated with distinct modes of ECM sensing

We hypothesized that interactions with the meningeal microenvironment would elicit both shared transcriptional responses and model-specific programs that could contribute to differences in metastatic colonization phenotype. Rather than assigning models to predefined architectural classes, we independently quantified the HMC-associated transcriptional response in D425, MED411, MED2112, and CHLA-01-MED, allowing conserved and divergent biological programs to emerge from the individual model responses.

For each model, we calculated the HMC-minus-Alone difference in mean log-normalized expression for each gene and performed preranked gene-set enrichment analysis using a common universe of 9,767 expressed genes (Figure 3A). The analysis evaluated 49 Hallmark and 878 Reactome pathways, revealing both shared and distinct transcriptional responses across models (Figure 3B-C; Supplemental Table 5). Given the acquisition of adhesion in co-culture relative to non-adherent neurospheres in tumor alone samples, it is notable that Reactome pathways associated with extracellular-matrix interactions demonstrated positive enrichment across all four models (Figure 3C).

**Figure 3.**
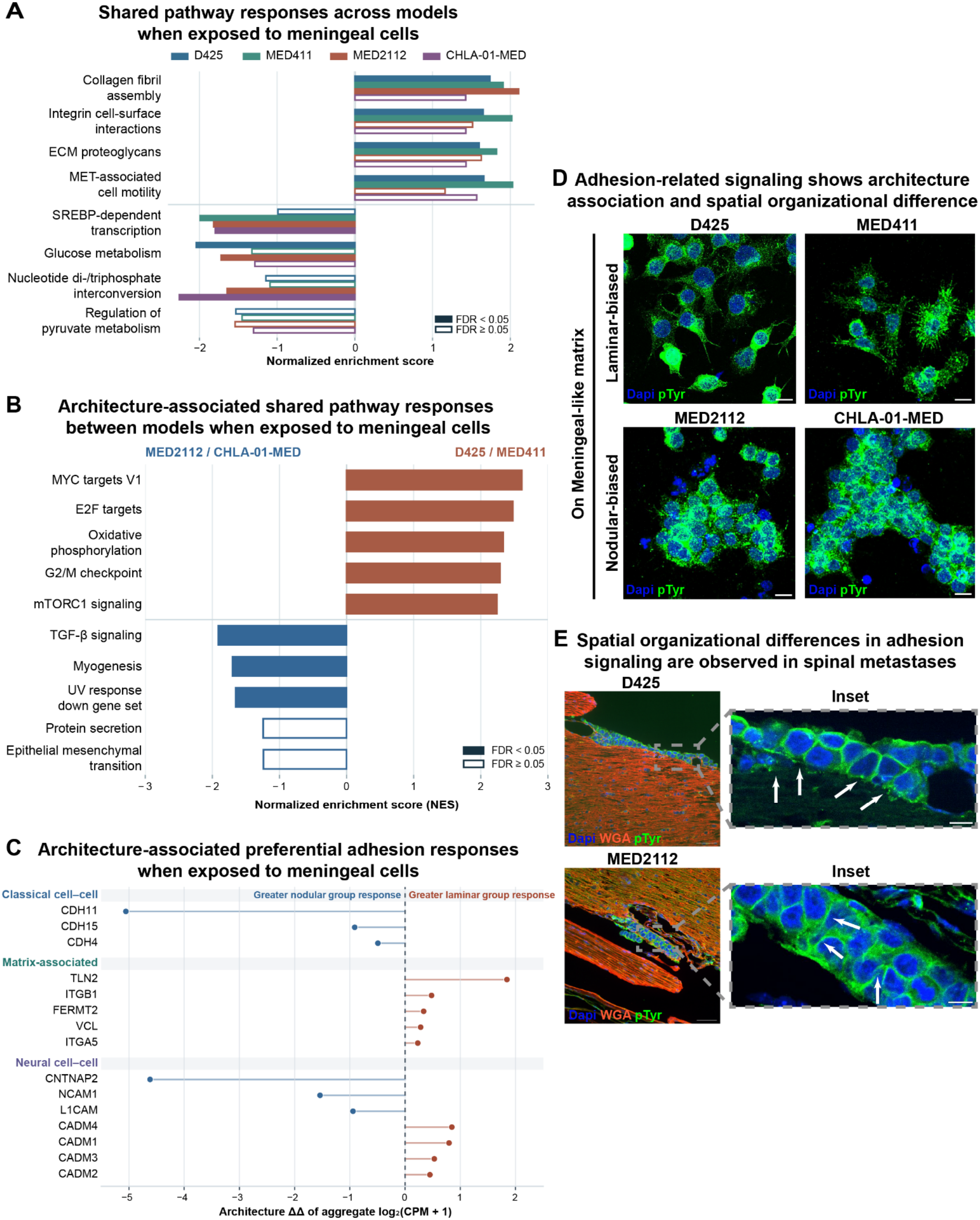
Meningeal exposure is associated with shared and model-biased adhesion responses. A) Gene set enrichment analysis demonstrating shared pathways with concordant enrichment direction across models. Solid box indicates FDR <0.05. B) GSEA that are discordant or enriched architecture comparing average of nodular and laminar models. C) For each gene, ΔΔ is the mean co-culture response in the laminar-biased models minus the mean response in the nodular-biased models. Positive values indicate a more positive response in laminar-biased models; negative values indicate a more positive response in nodular-biased models.D) Immunofluorescence of phospho-tyrosine (green, pY) demonstrating differential enrichment of pY in peripheral foci in laminar models versus cell-cell and intra-cellular enrichment in nodular models. Nuclei (blue, DAPI). Scale bar = 50 µm. E) Immunohistochemical staining of pY (green) in D425 and MED2112 spinal metastasis. Arrows in D425 denote small pY puncta adjacent to pial layer while in MED2112 demonstrating enrichment of pY at intercellular junctions. Wheat germ agglutin (WGA, red) highlights spinal cord and nerves. Nuclei (blue, DAPI). Scale bar = 50 µm.

Because of the distinct leptomeningeal colonization phenotypes exhibited by these models, with laminar-biased models favoring cell-extracellular matrix adhesion and nodular-biased models favoring cell-cell adhesion, we next investigated expression of genes involved in adhesion [29]. This analysis revealed relative enrichment of genes involved in cell-cell adhesion in CHLA-01-MED and MED2112, while expression of matrix-associated genes was increased in D425 and MED411 (Figure 3D, Supplemental Figure 3A, Supplemental Table 6). To investigate candidate extracellular cues that might contribute to these model- and architecture-enriched interactions, we applied ECM-focused ligand-receptor analyses to independently relate each architecture’s transcriptional response to ligands expressed by meningeal cells (Supplemental Figure 3B-C, Supplemental Table 7). This approach nominated overlapping but nonidentical sets of candidate extracellular ligands, including collagen-, laminin-, and thrombospondin-associated proteins. Among selected candidates, *COL11A1* and *COL4A1* were prominently prioritized in the D425 and MED411 responses, respectively, whereas *LAMA2* and *THBS4* featured in MED2112 and *EDIL3* in CHLA-01-MED. These computational predictions suggest that the same meningeal environment may be associated with different ligand–response relationships across tumor models. They provide candidate interactions for further investigation.

Finally, we examined whether differences in adhesion-associated transcription were accompanied by distinct spatial patterns of adhesion-related signaling. Phosphotyrosine immunostaining demonstrated peripheral, plaque-like enrichment in matrix-spreading D425 and MED411 cells, whereas MED2112 and CHLA-01-MED exhibited prominent phosphotyrosine enrichment at intercellular boundaries (Figure 3E). Corresponding organizational differences were observed in spinal metastatic lesions *in vivo* (Figure 3F). Although phospho-tyrosine localization does not identify the responsible receptors or kinases, these observations support distinct spatial organizations of tyrosine-phosphorylated signaling complexes associated with tumor–matrix and tumor–cell contacts.

Together, these analyses identify shared matrix-associated transcriptional responses superimposed on substantial model-specific differences in growth-related and adhesion-associated programs. Their correspondence with divergent patterns of cellular organization supports a role for the balance and localization of tumor–matrix and tumor–cell interactions in medulloblastoma leptomeningeal colonization. We next investigated whether direct engagement with meningeal ECM could influence the developmental transcriptional programs identified in our coculture models.

### Direct engagement with meningeal ECM is associated with model-dependent developmental transcriptional and phenotypic remodeling

The transcriptional analyses and protein-level observations implicated differential ECM interactions as a potential contributor to the leptomeningeal colonization phenotypes. To isolate the contribution of ECM from interactions with living meningeal cells, we examined whether direct engagement with a defined meningeal-like matrix could reproduce features of the colonization phenotypes observed in coculture (Figure 4A-B). Neurospheres from D425, MED411, MED2112, and CHLA-01-MED were plated onto a meningeal ECM and examined 72 hours after plating. Cellular organization was categorized using an ordinal scoring system ranging from compact nodular aggregates (score 0), through anchoring and mixed nodular–laminar phenotypes (scores 1–2), to laminar-dominant spreading (score 3). Across three recorded replicates per model, encompassing nine fields of view per model, D425 demonstrated extensive matrix-associated spreading, with laminar cells observed in all nine fields (100%; mean architecture score, 2.44). MED411 similarly exhibited frequent laminar spreading (8/9 fields, 88.9%; mean score, 2.00). In contrast, MED2112 retained predominantly compact or anchoring nodular organization, without laminar spreading in the sampled fields (0/9; mean score, 0.67), whereas CHLA-01-MED exhibited increased frequency of anchoring organization with limited laminar spreading (2/9; mean score, 1.22). These observations demonstrate that direct ECM engagement reproduces distinct, model-dependent colonization morphologies in the absence of living meningeal cells.

**Figure 4.**
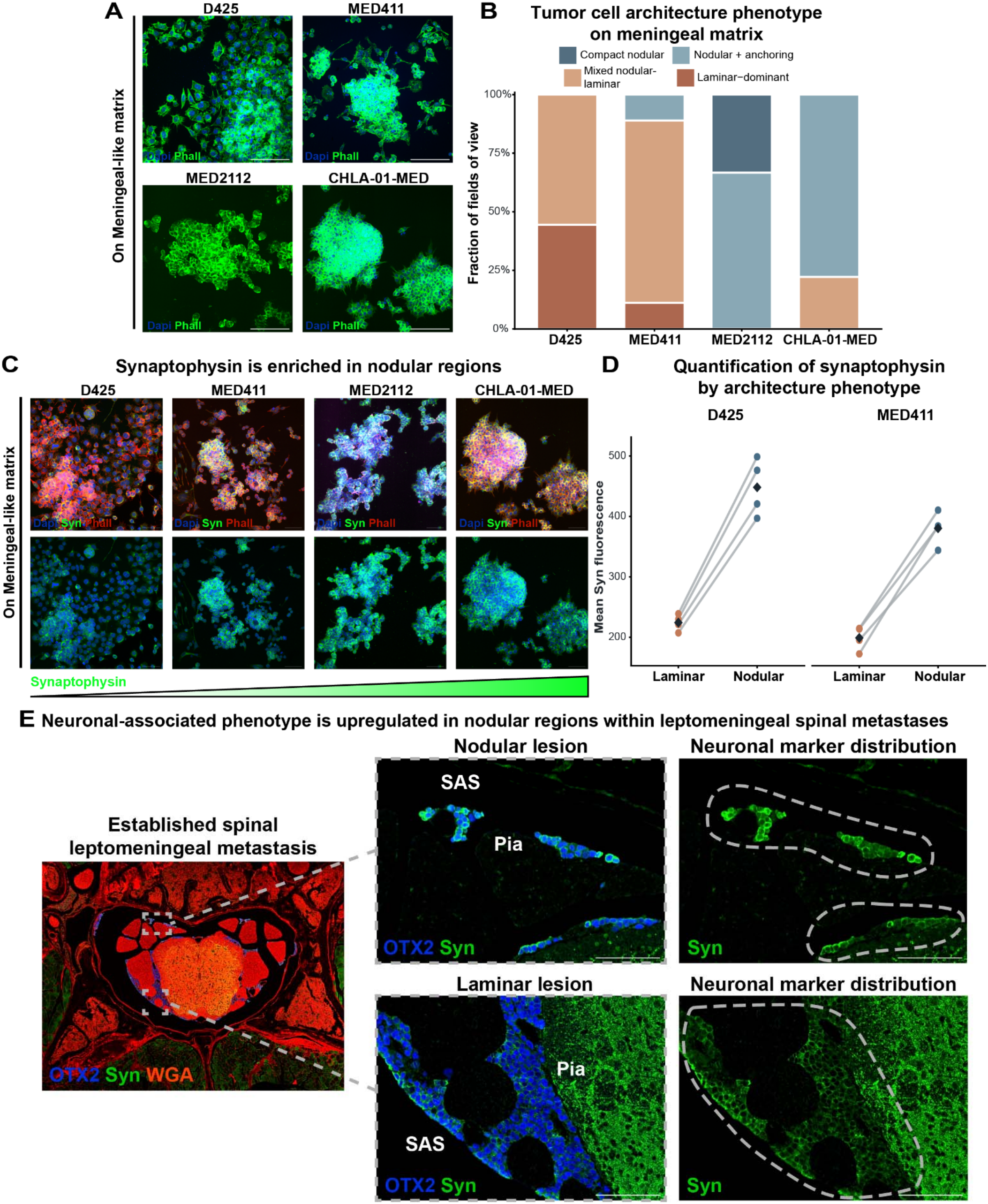
Synaptophysin expression varies with local tumor-cell organization. A-B) Medulloblastoma neurospheres plated on to meningeal cf-ECM for 72 hours and stained with phalloidin (green) and dapi (blue). Quantified per field of view for nodular (bright cortical actin, cell-cell adhesion), transition cells (cells that have spread on to matrix but not detached from nodules), or laminar (individual cells spread and distinct from nodules). Fields with laminar and nodular were labeled as mixed. n=3 independent experiments. C-D) Neurospheres plated on cf-ECM for 72 hours and stained for synaptophysin (green), phalloidin (red), and dapi (blue). Quantification of matched laminar and nodular cells within same field of view. n= 5 independent experiments E) Representative images of spontaneous spinal metastasis stained for synaptophysin (green), WGA (red), and OTX2 (blue). Insets demonstrate qualitative change in synaptophysin expression for cells closely approximated to pia versus the subarachnoid space (SAS). Scale bar = 50 µm. n=5 mice.

We next investigated whether matrix-associated organization was accompanied by differences in the expression of SYP, a neuronal-associated protein. Immunofluorescence analysis demonstrated pronounced differences between laminar and nodular regions within D425 and MED411 cultures (Figure 4C–D). Across four paired experiments per model, SYP fluorescence was consistently greater in nodular than adjacent laminar regions. In D425, the mean experiment-level fluorescence intensity was 448.2 in nodular regions compared with 224.4 in laminar regions (mean paired difference, 223.8 raw fluorescence units). Similarly, MED411 exhibited mean intensities of 380.4 and 199.1 in nodular and laminar regions, respectively (mean paired difference, 181.3 units). MED2112 and CHLA-01-MED exhibited comparatively prominent SYN expression within their predominantly nodular populations. Together, these findings establish a reproducible association between local matrix engagement and reduced neuronal differentiation-associated protein expression within models capable of adopting both laminar and nodular morphologies.

We next investigated whether the relationship between matrix proximity and neuronal-associated phenotype was evident within established leptomeningeal metastases. In spinal lesions formed by D425, OTX2-positive tumor cells directly adjacent to the pial basement membrane exhibited relatively low SYP expression, whereas cells positioned farther from the pial interface or loosely associated within the subarachnoid compartment demonstrated greater SYP immunoreactivity (Figure 4E–H). This spatial pattern was consistent with the reduced SYP expression observed in matrix-adherent cells *in vitro*.

To investigate whether direct ECM engagement contributed to developmental transcriptional remodeling, we analyzed bulk RNA-sequencing data from D425 and MED411 cultured under matrix-adherent or suspension conditions (three samples per condition per model, Supplemental Table 8). Genome-wide transcriptional responses to ECM adhesion showed limited concordance with those induced by living meningeal coculture (Spearman ρ = 0.10 for D425 and −0.10 for MED411, Supplemental Figure 4A-B). Nevertheless, ECM-adherent cells exhibited coordinated increases in Group 3/Group 4 continuum scores while reductions in several developmental reference programs, including photoreceptor-like and unipolar brush cell-associated signatures were pronounced in MED411 but not D425 (Supplementary Figure S4B-C). These findings suggest that direct ECM engagement contributes to selected, model-dependent transcriptional adaptations without but is not singularly responsible for driving broad transcriptional responses within the leptomeningeal microenvironment.

Collectively, these findings suggest that direct engagement with meningeal ECM was associated with decreased neuronal differentiation-associated programs. Based on the differential cellular states associated with distinct adhesion programs, we next investigated whether these ECM-associated colonization phenotypes differ functionally with respect to response to standard-of-care chemotherapy agents deployed against medulloblastoma.

### ECM-associated colonization states exhibit differential acute responses to chemotherapy

The association between matrix engagement, developmental transcription, and metastatic organization raised the possibility that spatially organized tumor populations might also differ in their responses to conventional chemotherapy. Accordingly, we examined chemotherapy-associated changes in cellular organization and apoptosis in D425 and MED411, prioritizing comparisons within individual models to distinguish microenvironment-associated phenotypes from intrinsic differences between tumor lines.

To model heterogeneous colonization states within a leptomeningeal-like environment, D425 and MED411 neurospheres were plated onto meningeal-like matrix and permitted to adhere for 72 hours, generating populations of matrix-spreading cells and multicellular aggregates. Cultures were subsequently treated with vehicle or cisplatin for an additional 72 hours before quantitative immunofluorescence analysis (Figure 5A). Spatial organization was assessed across five independent experiments per model by quantifying local nuclear neighborhoods. Following cisplatin treatment, D425 exhibited a substantial reduction in the proportion of nuclei possessing at least three neighboring nuclei within a 20-µm radius, from 57.7% in vehicle-treated cultures to 26.3% following cisplatin (mean paired difference, −31.5 percentage points). Correspondingly, median nearest-neighbor distance increased by 2.80 µm. MED411 exhibited a smaller change in the proportion of locally clustered nuclei, from 56.1% to 50.9% (mean paired difference, −5.2 percentage points), with an increase of 0.79 µm in median nearest-neighbor distance (Figure 5B–C). These findings demonstrate model-dependent alterations in spatial organization following chemotherapy, with D425 exhibiting a particularly pronounced reduction in densely clustered nuclear neighborhoods.

**Figure 5.**
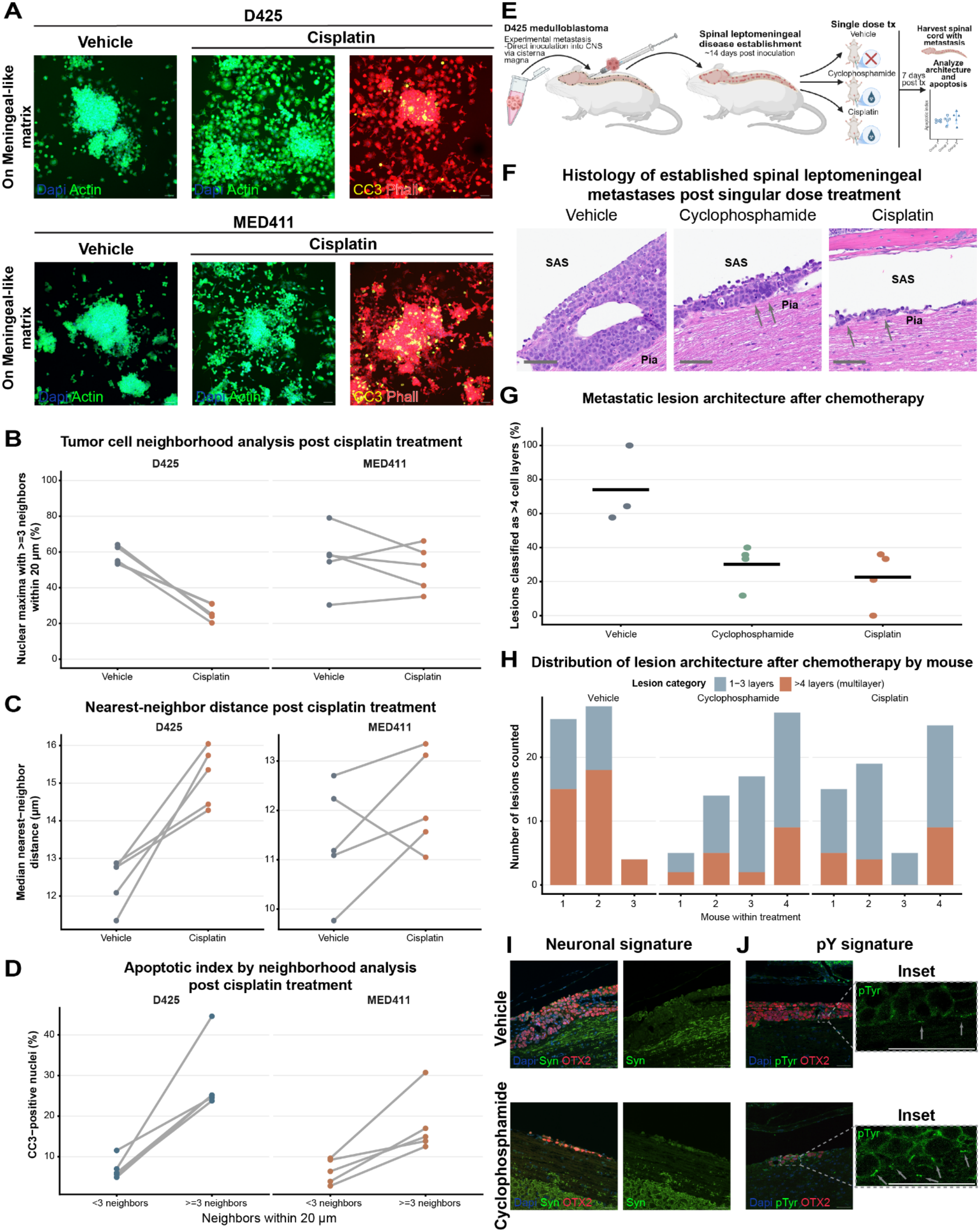
Acute chemotherapy response varies with local tumor-cell organization *in vitro* and *in vivo*. A-D) D425 or MED411 neurospheres were plated on cf-ECM for 72 hours then treated with vehicle (PBS) or cisplatin (5 µM) for 72 hours prior to staining for phalloidin and/or CC-3. Scale bar = 50 µm. Cell neighborhood analysis was calculated in vehicle and treated cells and CC3 was quantified in nodular versus laminar components on same field of view. n=4 independent experiments. E) Schematic for *in vivo* chemotherapy treatment of established leptomeningeal disease following cisterna magna seeding of tumor cells. Created in BioRender. Jimenez Garcia, L. (2026). F) Representative histological images of vehicle (n=3) and chemotherapy treated (n=4/treatment) disease in the cervical spinal leptomeninges. Scale bar = 80 µm. G-H) Semi-quantitative assessment of disease status after 1 dose of chemotherapy. I) Representative immunohistological images of vehicle and cyclophosphamide treated leptomeningeal disease labeled with SYN (green) and dapi (blue). J) Representative images of vehicle and cyclophosphamide treated leptomeningeal disease labeled with pY (green) and dapi (blue). Inset shows qualitative increase in pY puncta in chemotherapy treated lesions. Scale bar = 50 µm.

We next investigated whether local cellular organization was associated with differences in apoptosis following cisplatin exposure. Cleaved caspase-3 (CC3) positivity was quantified within the same spatial framework, comparing nuclei in clustered neighborhoods (at least three neighboring nuclei within 20 µm) with those in dispersed neighborhoods (fewer than three neighbors). Across five experiments per model, CC3 positivity was consistently greater in clustered regions. In D425, the mean CC3-positive fraction was 28.6% in clustered neighborhoods compared with 7.0% in dispersed neighborhoods (mean paired difference, +21.6 percentage points). MED411 exhibited a similar relationship, with CC3 positivity of 17.8% and 6.4% in clustered and dispersed neighborhoods, respectively (mean paired difference, +11.4 percentage points) (Figure 5D–E). These observations demonstrate spatial heterogeneity in apoptosis-associated responses following cisplatin treatment, with cells occupying locally dispersed, ECM-associated regions exhibiting lower CC3 positivity than those within densely clustered populations where cell-cell adhesion is predominant.

Having identified spatially heterogeneous chemotherapy responses *in vitro*, we next examined whether treatment-associated differences in metastatic organization were evident within established leptomeningeal disease *in vivo*. Mice bearing disseminated D425 leptomeningeal tumors were treated with vehicle, cyclophosphamide, or cisplatin, and spinal metastatic lesions were evaluated histologically (Figure 5F). Vehicle-treated animals exhibited characteristic multilayer leptomeningeal deposits extending from the pial basement membrane into the subarachnoid compartment. In contrast, chemotherapy-treated animals demonstrated a greater representation of thinner metastatic deposits, frequently consisting of cells closely associated with the pial interface (Figure 5G–J).

To quantify these differences, metastatic deposits were classified according to lesion thickness, and the proportion of lesions in the greater-than-four-cell-layer category was calculated for each mouse. Vehicle-treated animals demonstrated a mean of 74.0% of counted lesions within this thicker category (n=3 mice), compared with 30.2% following cyclophosphamide (n=4) and 22.6% following cisplatin (n=4). A mouse-level global permutation comparison supported differences among treatment groups (P=0.0294), although the individual treatment-versus-vehicle comparisons did not remain significant following multiplicity adjustment. Taken together, these *in vitro* and *in vivo* findings indicate that chemotherapy response is associated with the spatial organization of medulloblastoma cells within matrix-containing environments. Although these observations do not distinguish preferential survival of pre-existing matrix-associated populations from treatment-induced reorganization or selection, they suggest that the relationship between metastatic cells and the leptomeningeal extracellular matrix may be an important determinant of therapeutic response.

## Discussion

Our findings reveal a relationship between developmental heterogeneity, meningeal microenvironmental interactions, and spatially organized therapeutic responses in medulloblastoma leptomeningeal metastasis. Across four architecture-biased models, tumor cells occupied distinct but overlapping positions along the Group 3/4 developmental continuum and demonstrated model-dependent transcriptional remodeling following meningeal exposure. Within individual tumor models and established metastases, proximity to meningeal ECM was associated with reduced neuronal differentiation-associated protein expression. These spatially organized populations also exhibited heterogeneous acute responses to chemotherapy. Together, these observations suggest that metastatic morphology captures aspects of tumor–niche organization but does not necessarily define discrete developmental identities. These findings extend our previous work defining laminar and nodular modes of leptomeningeal colonization by establishing what these architectures may report about underlying tumor-cell state and therapeutic behavior [29].

Clinical studies have long suggested that the architecture of medulloblastoma metastasis contains biological information [8, 16, 17]. Group 3 tumors are enriched for diffuse laminar dissemination, whereas Group 4 tumors more frequently form discrete nodular deposits. Metastatic morphology has also been associated with outcome, with patients harboring nodular disease experiencing better survival than those with laminar dissemination in historical cohorts [14]. Nevertheless, neither relationship is absolute. Group 3 and Group 4 tumors can exhibit overlapping metastatic patterns, and individual patients may harbor lesions with mixed or intermediate morphologies. Our findings provide a biological framework for this heterogeneity. Rather than defining separate laminar and nodular tumor classes, architecture appears to provide a spatial readout of the developmental states available within a tumor and how those states interact with the local metastatic niche. In this model, molecular subgroup constrains metastatic behavior without uniquely determining it.

This interpretation is consistent with the emerging view of Group 3 and Group 4 medulloblastoma as a continuous developmental spectrum. Williamson and colleagues demonstrated that these tumors have intermediate positions between archetypal Group 3 and Group 4 transcriptional poles, while Smith and colleagues linked their molecular diversity to states along a shared rhombic-lip developmental trajectory [19, 20]. Our single-cell analyses extend these observations to experimental models of leptomeningeal dissemination. Each model displayed a characteristic distribution of molecular and developmental programs, but none consisted of a uniform cell state. Moreover, architecture-biased models were not cleanly segregated along a single transcriptional axis. These findings argue against equating laminar growth with a fixed Group 3-like state or nodular growth with a fixed Group 4-like state. Instead, tumor-intrinsic biology appears to define a range of accessible states whose relative abundance and behavior may favor particular forms of leptomeningeal organization.

This study has several limitations. The model panel captures only a portion of the molecular diversity present across Group 3 and Group 4 medulloblastoma. Single-cell comparisons were generated from one library per model and condition; consequently, individual cells provide descriptive information about state distributions but do not constitute independent biological treatment replicates. Developmental-reference scores measure transcriptional similarity to published programs and should not be interpreted as definitive assignments of cellular ancestry or developmental fate. Comparisons across single-cell, bulk RNA-sequencing, and human microarray datasets also rely on different scoring frameworks and are therefore directionally, but not numerically, comparable. In addition, bulk human primary and metastatic samples contain variable contributions from tumor, neural, and stromal compartments. Finally, the spatial protein markers used here capture selected aspects of neuronal differentiation and adhesion-associated signaling but cannot reconstruct the complete transcriptional state of individual cells.

Despite these limitations, single-cell profiling, defined ECM assays, spatial validation, and functional treatment studies supports a unified model of medulloblastoma leptomeningeal colonization. Leptomeningeal lesions are composed of heterogeneous, tumor-constrained states whose organization reflects differential access to and engagement with meningeal ECM. By linking developmental-state composition to metastatic architecture and acute chemotherapy response, this work provides a framework for understanding why disseminated medulloblastoma cells within the same anatomical compartment may display distinct biological and therapeutic behaviors. More broadly, it emphasizes that the biology of metastatic medulloblastoma cannot be inferred solely from molecular subgroup or from the primary tumor, but must be considered in the spatial context of the leptomeningeal niche.

## Acknowledgements

We are grateful to members of the laboratory of Dr. Ryan Roberts for valuable discussions and critical reading of this manuscript. We also acknowledge the Histopathology, Genomics, and Microscopy Core facilities at Nationwide Children’s Hospital Abigail Wexner Research Institute for their excellent technical expertise.

## Declaration of Artificial Intelligence (AI) use

During the preparation of this work, the authors utilized ChatGPT/Codex6 (OpenAI) for manuscript editing (style and readability), formatting of tables, code generation, troubleshooting, and cleaning to be used in Seurat/R environment. AI was not used to generate results, graphs, or schematics in this article. The authors have reviewed and edited the content as needed and take full responsibility for the content of the published article.

## Funding

This work was funded by CancerFree KIDS (Wolf Pack Research Grant, JBR), St. Baldrick’s Foundation Miracles in Memory of Michael Scholar Award (JBR), Alex’s Lemonade Stand Foundation Young Investigator Award (JBR), Hyundai Hope On Wheels Bridge2K (JBR), and Nationwide Children’s Hospital (JBR). LJG is supported by Pelotonia on a Pelotonia Graduate Scholar fellowship. RDR is supported by Alex’s Lemonade Stand Crazy 8 Award, NIH R01CA260178, NIH CTSA Grant UL1TR002733, CancerFree KIDS Foundation, and Nationwide Children’s Director Strategic Development Fund.

## Conflicts of interest

The authors have no financial or personal conflicts of interest related to this work.

## Authorship

LJG and JBR: designed study, performed experiments, wrote manuscript

ACG: designed study, performed experiments, and edited manuscript

LNR, KAP, AMA, RRG: performed experiments and edited manuscript

MVC: performed bioinformatic analysis and edited manuscript

RDR: provided critical reagents and edited manuscript

JBR: supervised and is responsible for this study

## Data Availability

Single cell and bulk transcriptomic sequencing data are being processed for submission to GEO. All code used in this manuscript will be deposited on Github at https://github.com/kidcancerlab.

## Notes

### Competing Interest Statement

The authors have declared no competing interest.

## References

1. Kool, M., et al., Molecular subgroups of medulloblastoma: an international meta-analysis of transcriptome, genetic aberrations, and clinical data of WNT, SHH, Group 3, and Group 4 medulloblastomas. Acta Neuropathologica, 2012. 123(4): p. 473–484.

2. Northcott, P.A., et al., Medulloblastoma Comprises Four Distinct Molecular Variants. Journal of Clinical Oncology, 2011. 29(11): p. 1408–1414.

3. Orr, B.A., Pathology, diagnostics, and classification of medulloblastoma. Brain Pathology, 2020. 30(3): p. 664–678.

4. Hovestadt, V., et al., Medulloblastomics revisited: biological and clinical insights from thousands of patients. Nat Rev Cancer, 2020. 20(1): p. 42–56.

5. Cavalli, F.M.G., et al., Intertumoral Heterogeneity within Medulloblastoma Subgroups. Cancer Cell, 2017. 31(6): p. 737–754.e6.

6. Levy, A.S., et al., Temozolomide with irinotecan versus temozolomide, irinotecan plus bevacizumab for recurrent medulloblastoma of childhood: Report of a COG randomized Phase II screening trial. Pediatric Blood & Cancer, 2021. 68(8).

7. Kumar, R., et al., Clinical Outcomes and Patient-Matched Molecular Composition of Relapsed Medulloblastoma. Journal of Clinical Oncology, 2021. 39(7): p. 807–821.

8. Hill, R.M., et al., Time, pattern, and outcome of medulloblastoma relapse and their association with tumour biology at diagnosis and therapy: a multicentre cohort study. The Lancet Child & Adolescent Health, 2020. 4(12): p. 865–874.

9. Ramaswamy, V., et al., Recurrence patterns across medulloblastoma subgroups: an integrated clinical and molecular analysis. The Lancet Oncology, 2013. 14(12): p. 1200–1207.

10. Packer, R.J. and G. Vezina, Management of and prognosis with medulloblastoma: therapy at a crossroads. Arch Neurol, 2008. 65(11): p. 1419–24.

11. Fults, D.W., M.D. Taylor, and L. Garzia, Leptomeningeal dissemination: a sinister pattern of medulloblastoma growth. Journal of Neurosurgery: Pediatrics, 2019. 23(5): p. 613–621.

12. Cocito, C., et al., Leptomeningeal dissemination in pediatric brain tumors. Neoplasia, 2023. 39: p. 100898.

13. Sener, U., P. Kumthekar, and A. Boire, Advances in the diagnosis, evaluation, and management of leptomeningeal disease. Neuro-Oncology Advances, 2021. 3(Supplement_5): p. v86–v95.

14. Dufour, C., et al., Metastatic Medulloblastoma in Childhood: Chang’s Classification Revisited. Int J Surg Oncol, 2012. 2012: p. 245385.

15. Wilcox, J.A., et al., Leptomeningeal metastases from solid tumors: A Society for Neuro-Oncology and American Society of Clinical Oncology consensus review on clinical management and future directions. Neuro Oncol, 2024. 26(10): p. 1781–1804.

16. Zapotocky, M., et al., Differential patterns of metastatic dissemination across medulloblastoma subgroups. Journal of Neurosurgery: Pediatrics, 2018. 21(2): p. 145–152.

17. Mata-Mbemba, D., et al., MRI Characteristics of Primary Tumors and Metastatic Lesions in Molecular Subgroups of Pediatric Medulloblastoma: A Single-Center Study. AJNR Am J Neuroradiol, 2018. 39(5): p. 949–955.

18. Hovestadt, V., et al., Resolving medulloblastoma cellular architecture by single-cell genomics. Nature, 2019. 572(7767): p. 74–79.

19. Williamson, D., et al., Medulloblastoma group 3 and 4 tumors comprise a clinically and biologically significant expression continuum reflecting human cerebellar development. Cell Reports, 2022. 40(5): p. 111162.

20. Smith, K.S., et al., Unified rhombic lip origins of group 3 and group 4 medulloblastoma. Nature, 2022. 609(7929): p. 1012–1020.

21. Hendrikse, L.D., et al., Failure of human rhombic lip differentiation underlies medulloblastoma formation. Nature, 2022. 609(7929): p. 1021–1028.

22. Joshi, P., et al., Cell-state plasticity drives heterogeneity in Group 3/4 medulloblastoma. bioRxiv, 2026: p. 2024.02.09.579680.

23. Abeysundara, N., et al., Metastatic medulloblastoma remodels the local leptomeningeal microenvironment to promote further metastatic colonization and growth. Nat Cell Biol, 2025. 27(5): p. 863–874.

24. Holmberg, K.O., et al., Drivers Underlying Metastasis and Relapse in Medulloblastoma and Targeting Strategies. Cancers, 2024. 16(9): p. 1752.

25. Li, M., Y. Deng, and W. Zhang, Molecular Determinants of Medulloblastoma Metastasis and Leptomeningeal Dissemination. Molecular Cancer Research, 2021. 19(5): p. 743–752.

26. Van Ommeren, R., et al., The molecular biology of medulloblastoma metastasis. Brain Pathology, 2020. 30(3): p. 691–702.

27. Morrissy, A.S., et al., Divergent clonal selection dominates medulloblastoma at recurrence. Nature, 2016. 529(7586): p. 351–357.

28. Wang, X., et al., Medulloblastoma subgroups remain stable across primary and metastatic compartments. Acta Neuropathologica, 2015. 129(3): p. 449–457.

29. Jimenez Garcia, L., et al., Meningeal-tumor interactions define distinct modes of leptomeningeal colonization in Group 3 medulloblastoma. Acta Neuropathol Commun, 2026. 14(1).

30. Brabetz, S., et al., A biobank of patient-derived pediatric brain tumor models. Nat Med, 2018. 24(11): p. 1752–1761.

31. Xu, J., et al., Disseminated Medulloblastoma in a Child with Germline BRCA2 6174delT Mutation and without Fanconi Anemia. Front Oncol, 2015. 5: p. 191.

32. Bigner, S.H., et al., Amplification of the c-myc gene in human medulloblastoma cell lines and xenografts. Cancer Res, 1990. 50(8): p. 2347–50.

33. Hao, Y., et al., Dictionary learning for integrative, multimodal and scalable single-cell analysis. Nat Biotechnol, 2024. 42(2): p. 293–304.

34. Schindelin, J., et al., Fiji: an open-source platform for biological-image analysis. Nat Methods, 2012. 9(7): p. 676–82.

35. Visvanathan, A., et al., Early rhombic lip Protogenin(+ve) stem cells in a human-specific neurovascular niche initiate and maintain group 3 medulloblastoma. Cell, 2024. 187(17): p. 4733–4750 e26.

36. Andreatta, M. and S.J. Carmona, UCell: Robust and scalable single-cell gene signature scoring. Comput Struct Biotechnol J, 2021. 19: p. 3796–3798.

