## Supplemental methods and figures for "Developmental heterogeneity and leptomeningeal niche interactions in medulloblastoma: Links to spatial organization and chemotherapy response"

**Supplementary Methods**

S1. Single-cell RNA sequencing, preprocessing, and tumor-cell identification

Cell preparation and sequencing. Medulloblastoma neurospheres were harvested by centrifugation, whereas adherent human meningeal cells (HMCs) and tumor–HMC cocultures were collected by gentle trypsinization. Following dissociation into single-cell suspensions, single-cell RNA-sequencing libraries were prepared using the Chromium Single Cell 3′ RNA-seq platform with Reagent Kit v3.1 (10x Genomics, PN-1000121), according to the manufacturer's instructions. Library quality and quantity were assessed using an Agilent 2100 Bioanalyzer and the High Sensitivity DNA Reagents kit (Agilent, 5607-4626). Libraries were sequenced using an Illumina NovaSeq 6000.

Raw sequencing reads were processed using Cell Ranger version 7 (10x Genomics) and aligned to the hg19 human reference genome. Nine sequencing libraries were generated, corresponding to D425, MED411, MED2112, and CHLA-MED-01 cultured independently or with HMCs, together with an HMC-only reference culture.

Quality control and preprocessing. Cell Ranger-filtered gene–barcode matrices were imported into Seurat. Cells expressing fewer than 300 or more than 8,000 unique genes, or exhibiting mitochondrial transcript percentages greater than 15%, were excluded. Mitochondrial transcript percentages were calculated using genes with the mitochondrial gene prefix.

RNA expression was normalized using Seurat's LogNormalize method. Individual libraries were merged into a single Seurat object without batch integration, preserving original model, condition, and library identifiers. The non-integrated RNA-expression data were used for variable-feature selection, scaling, principal component analysis (PCA), nearest-neighbor graph construction, unsupervised clustering, and Uniform Manifold Approximation and Projection (UMAP) visualization.

Tumor-cell identification. Cell populations were annotated using canonical medulloblastoma and meningeal stromal markers together with their original sample identities. Clusters exhibiting meningeal-associated transcriptional programs were identified using the HMC-only reference and tumor–HMC coculture datasets. Additional sample-aware evaluation was performed for mixed-marker populations and suspected residual HMC-like profiles within tumor-associated libraries.

Following exclusion of non-tumor populations and selected suspected HMC-like cells, a cleaned tumor-cell dataset was generated for downstream analysis. The final dataset comprised 32,048 tumor cells across eight model-condition libraries: D425 (3,500 Alone; 2,233 HMC), MED411 (7,561 Alone; 729 HMC), MED2112 (8,036 Alone; 624 HMC), and CHLA-MED-01 (8,699 Alone; 666 HMC). The independent HMC-only library was retained for stromal annotation and exploratory niche analyses.

All primary single-cell transcriptomic analyses used the non-integrated RNA dataset. Log-normalized RNA expression was used for gene-expression comparisons, whereas UCell scoring was performed using the corresponding RNA count matrix.

S2. Group 3/Group 4 transcriptional continuum scoring

A published ranked Group 3/Group 4 transcriptional signature (Williamson et al.;[1]) was used to estimate the relative transcriptional position of individual medulloblastoma cells along the Group 3/Group 4 molecular continuum.

Genes represented in the single-cell expression matrix were matched to the published ranked signature. For each represented gene, log-normalized expression was standardized across cells. Standardized expression values were multiplied by their corresponding signed ranking statistics, summed within each cell, and normalized by the sum of the absolute ranking weights of the represented genes. The resulting weighted scores were subsequently z-standardized across cells.

Positive scores were oriented toward the Group 3-like transcriptional pole, whereas negative scores indicated relatively Group 4-like transcriptional identity. The original calculated scores were preserved throughout subsequent analyses without recalculation or replacement.

Of 32,048 tumor cells, 31,230 had finite continuum scores; 818 cells had missing or nonfinite scores. Cells with unavailable scores were excluded only from analyses requiring the continuum measure and were retained for other eligible analyses. Missing values were not imputed.

Continuum-score distributions were summarized separately by tumor model and culture condition. HMC-associated changes were calculated as the difference between median HMC-exposed and Alone scores within each model. These comparisons characterized differences between sampled populations rather than transcriptional transitions of individually tracked cells.

S3. Developmental reference-gene signatures and UCell scoring

Developmental transcriptional programs were evaluated using published reference gene sets derived from human fetal cerebellar development and medulloblastoma, including Smith et al., Joshi et al., and Visvanathan et al. [2-4].

Reference gene sets were assembled from their original supplementary source files, preserving signature identity, source provenance, and gene membership. A reference library comprising 163 published signatures was assembled, of which 48 eligible signatures were scored across the 32,048 tumor cells.

Individual cellular enrichment scores were calculated using ScoreSignatures_UCell from the UCell R package, with maxRank = 1500. UCell evaluates relative enrichment of signature genes using within-cell gene-expression ranks.

Primary developmental signatures. Four Smith reference signatures were selected for primary developmental characterization: rhombic lip–ventricular zone (RL-VZ), rhombic lip–subventricular zone (RL-SVZ), photoreceptor-like, and unipolar brush cell (UBC)-associated programs.

Additional Joshi weighted gene co-expression network analysis (WGCNA) modules were evaluated as complementary references, including ME2 (neuronal-associated), ME6 (UBC-associated), ME7 (mitotic), ME8 (replication-associated), ME9 (MYC-associated), ME12, and ME16 (photoreceptor-associated). Selected Visvanathan embryonic and medulloblastoma transcriptional signatures were evaluated as exploratory developmental references.

Developmental-program scores were summarized within each model and culture condition using medians, interquartile ranges, and distributional quantiles. Absolute UCell scores were not directly compared across unrelated signatures because differences in gene-set composition and detection can influence their scoring distributions.

Meningeal-associated developmental responses. For each model and developmental signature, raw condition-associated changes were calculated as differences in mean and median UCell scores between HMC-exposed and Alone cells.

Sensitivity analyses evaluated the influence of sequencing depth and cell-cycle-associated transcription. Model-specific linear regression models were fitted with UCell score as the dependent variable and HMC condition, log-transformed RNA counts, and predefined S-phase and G2/M-associated transcriptional measures as covariates. The regression coefficient associated with HMC condition was retained as the adjusted difference in developmental-program score.

Relationships between developmental signatures and the Williamson continuum were evaluated using Spearman rank correlations stratified by tumor model and culture condition. Additional analyses assessed overlapping gene membership between reference programs and selected scores recalculated after exclusion of shared signature genes.

The developmental reference analyses did not assign cells to mutually exclusive precursor, intermediate, or differentiated categories. Instead, published developmental signatures were evaluated as continuous transcriptional programs that could coexist within individual tumor cells.

S4. Held-out analysis of meningeal-associated transcriptional remodeling

Model-specific transcriptional reference spaces were constructed using tumor cells cultured alone to evaluate the extent and direction of transcriptional remodeling following HMC exposure.

Construction of baseline transcriptional reference spaces. For each tumor model, up to 2,000 highly variable genes were identified from Alone cells using Seurat's variance-stabilizing feature-selection procedure (vst). Mitochondrial and ribosomal genes were excluded from the selected feature set.

Gene-expression values were centered and scaled using means and standard deviations estimated exclusively from Alone cells. PCA was performed on the Alone population, retaining up to 20 principal components. HMC-exposed cells were subsequently projected into the fixed reference space using the Alone-derived gene-scaling parameters and principal-component loadings.

Held-out response-axis analysis. Fivefold cell-level cross-validation was performed using folds stratified by culture condition. Within each training fold, the difference between the HMC and Alone centroids in PCA space was calculated and normalized to a unit vector defining the HMC-associated response direction.

Held-out Alone and HMC-exposed cells were projected onto the training-derived response vector. Projected coordinates were normalized to the median Euclidean distance between training Alone cells and the corresponding Alone centroid, termed the baseline-state radius.

The primary transcriptional displacement statistic was calculated as the difference between the median held-out HMC and Alone response-axis projections, expressed in units of baseline-state radius.

The underlying PCA reference was fitted using the complete Alone population and was not independently refitted within each cross-validation fold. Cross-validation therefore separated response-axis estimation from evaluation of held-out-cell projections but did not independently validate feature selection or the original PCA basis.

Transcriptional dispersion. Heterogeneity within the PCA reference space was quantified along the HMC response axis (parallel dispersion) and in the remaining dimensions orthogonal to that axis. Condition-associated changes were expressed as log2 ratios of HMC to Alone dispersion.

Baseline transcriptional support. Nearest-neighbor distances were calculated in the fixed PCA reference space to evaluate whether HMC-exposed cells occupied transcriptional regions outside the Alone-defined distribution.

For Alone cells, distances to the 30th nearest Alone neighbor were used to construct a reference distance distribution. The 95th percentile of this distribution defined the baseline-support threshold. HMC-exposed cells were classified as outside baseline support when the distance to their 30th nearest Alone neighbor exceeded this threshold.

To reduce sensitivity to differences in sampled cell numbers, baseline-support analysis was repeated over 100 equal-cell subsampling iterations. The number of cells sampled per condition was determined by the smaller available population, capped at 2,000 cells. Median outside-support fractions and subsampling distributions were recorded.

These procedures characterized transcriptional displacement, dispersion, and representation relative to the sampled baseline population. Subsampling ranges described numerical stability and were not interpreted as confidence intervals for independent biological experiments.

S5. Model-specific transcriptional responses and gene-set enrichment

For each of the four tumor models, the transcriptional response to HMC coculture was calculated independently at the gene level.

For gene *g* in model *m*, the response was defined as:

Δ(g,m) = mean expression(g,m,HMC) − mean expression(g,m,Alone).

Mean expression was calculated from the log-normalized RNA data. Positive values indicated greater average expression following HMC exposure, whereas negative values indicated lower average expression. These differences were used as signed gene-ranking statistics rather than conventional gene-level log2 fold changes.

Primary gene-set enrichment analysis. A common expressed-gene universe was defined by retaining genes detected in at least 3% of cells in either culture condition within each of the four models. Genes were ranked independently according to their HMC-minus-Alone response for D425, MED411, MED2112, and CHLA-MED-01.

Preranked gene-set enrichment analysis was performed using fgseaMultilevel from the *fgsea* R package, with human Hallmark and Reactome pathways obtained through *msigdbr*. Pathways containing 15–500 represented genes were evaluated.

Enrichment was summarized using normalized enrichment scores (NES). Positive NES values indicated enrichment toward genes with greater expression following HMC exposure, whereas negative NES values indicated enrichment toward genes associated with the Alone condition.

Shared and model-specific transcriptional programs. Pathway responses were compared across models using the direction and magnitude of NES values. Descriptive pathway-intersection analyses were performed using absolute NES thresholds of 1.2, 1.4, and 1.6.

A sensitivity analysis repeated enrichment using independently defined model-specific gene universes, retaining genes detected in at least 5% of cells in either condition within the corresponding model.

Leading-edge genes were examined for selected shared and divergent pathways. Particular attention was given to overlapping ribosomal and translation-associated genes and to stromal-associated extracellular-matrix transcripts that might reflect residual HMC-like profiles or tumor–HMC doublets.

Adhesion-associated transcriptional programs. A curated gene inventory encompassing integrin subunits, focal-adhesion proteins, extracellular-matrix-associated interactions, cell-junction components, and neural cell–cell adhesion genes was examined using the model-specific HMC transcriptional responses. Individual gene-level responses were retained separately for each tumor model.

Exploratory architecture-associated comparisons. A secondary architecture-response contrast was calculated using equal model weighting. HMC responses were averaged within predominantly laminar-associated models (D425 and MED411) and predominantly nodular-associated models (MED2112 and CHLA-MED-01).

The difference between the two mean responses defined the architecture-associated ΔΔ contrast. Positive values represented relatively greater HMC-associated responses in laminar-associated models, whereas negative values represented relatively greater responses in nodular-associated models. Exploratory enrichment using GO Biological Process and Reactome gene sets was retained as secondary analysis.

S6. Developmental transcriptional analysis of ECM-adherent cultures

Bulk RNA-sequencing data from D425 and MED411 cells cultured under ECM-adherent or suspension conditions were analyzed to examine developmental transcriptional programs associated with direct matrix engagement. Three samples per condition were available for each model. Total RNA was isolated from cell pellets using Invitrogen TRIzol Reagent (Thermo Fisher Scientific, 15596018) according to the manufacturer's instructions. RNA-sequencing libraries were prepared and sequenced by the Institute for Genomic Medicine (IGM) Core at Nationwide Children's Hospital.

Gene-expression data and filtering. Gene-level expression data and existing differential-expression statistics were obtained from the original *edgeR* analysis workbook. Genes were retained when they exhibited nonnegative log counts per million and finite expression measurements across all six samples within each model. When duplicated gene symbols were present, the entry with the highest reported average abundance was retained.

The original bulk differential-expression contrast was oriented as suspension relative to ECM-adherent culture. For subsequent comparison with HMC-associated transcriptional responses, the sign of the reported log2 fold change was reversed so that positive values indicated greater expression in ECM-adherent cells. This orientation was checked against the corresponding sample-expression measurements and condition means.

Developmental reference scoring. The original Smith, Joshi, and Visvanathan developmental reference gene sets were applied without redefining gene membership. Within each model, genes were assigned normalized expression ranks independently in each sample. Ranks were scaled from 0 to 1 and centered by subtracting 0.5. Developmental-program scores were calculated as the mean centered rank of represented signature genes.

Gene sets were considered eligible when at least 50% of published genes and at least eight genes were represented, with a minimum of six represented genes permitted for the exploratory Visvanathan CS12 neural stem cell reference.

Condition-associated developmental differences were calculated independently within each model as the mean ECM-adherent score minus the mean suspension score and expressed in percentile points. The three individual sample scores per condition were retained for visualization. The nine possible adherent-versus-suspension sample contrasts were additionally examined descriptively to evaluate separation between conditions.

Bulk Group 3/Group 4 continuum projection. An exploratory Group 3/Group 4 projection was calculated using the original signed Williamson gene weights. Within each model, expression of represented genes was standardized across its six bulk samples, multiplied by the corresponding signed weights, and normalized by the sum of absolute represented weights.

A sensitivity analysis applied the same signed weights to within-sample centered expression ranks. Because these bulk projections used assay-specific scaling, their numerical values were not considered interchangeable with the frozen single-cell Williamson scores.

Comparisons between bulk ECM-associated responses and single-cell HMC-associated responses were restricted to the direction of changes in matched genes and published developmental programs.

S7. Paired human primary–metastasis developmental analysis

The published GSE63668 medulloblastoma expression dataset was reanalyzed to examine developmental transcriptional differences between matched primary and metastatic specimens[5].

Eight patients with Group 3 or Group 4 medulloblastoma and matched primary and metastatic samples were retained, comprising 19 eligible expression arrays. Previously audited patient annotations, molecular subgroup assignments, and the exclusion of a discordantly annotated sample were preserved.

The original Williamson continuum ranking was applied using the existing frozen human scoring framework. Positive scores indicated relatively Group 3-like transcriptional position.

Developmental transcriptional programs were evaluated using the published Smith, Joshi, and Visvanathan reference gene sets. Genes represented in each expression array were assigned normalized within-array percentile ranks, centered at zero. Developmental-program scores were calculated as the mean centered rank of represented signature genes.

For patients with multiple metastatic specimens, metastatic scores were averaged within patient before comparison with the matched primary specimen. Patient-level differences were calculated as mean metastatic score minus primary score. Individual metastatic samples were also examined to characterize within-patient heterogeneity.

Associations between patient-level changes in developmental-program scores and changes in the Williamson continuum were summarized using Spearman rank correlations.

Because the expression measurements were obtained from bulk tissue, differences in transcriptional scores could reflect tumor-cell transcriptional variation, clonal representation, tumor purity, or differences in nonmalignant tissue composition.

S8. NicheNet analysis of meningeal extracellular ligands

Potential meningeal-derived extracellular ligands associated with tumor transcriptional responses were prioritized using the *nichenetr* R package[6].

HMCs were designated as sender populations and medulloblastoma cells as receiver populations. The candidate sender universe was restricted to HMC-expressed core-matrisome ligands, including collagen-family proteins, extracellular glycoproteins, and proteoglycans. A common HMC sender ligand universe was used across all four tumor models.

For each receiver model, candidate transcriptional response genes were identified according to positive HMC-minus-Alone expression differences and restricted to genes represented in the expressed receiver background. Receiver-response gene-set sizes were matched across models using the smallest eligible gene set.

Candidate ligands were required to have support from the NicheNet ligand–receptor network and receptor expression within the corresponding receiver population, using a minimum receptor detection frequency of 5%.

Ligand activities were calculated using the NicheNet prior ligand–target regulatory matrix and ranked by corrected area under the precision–recall curve, when available.

A secondary analysis restricted ligand eligibility to interactions supported by curated extracellular-matrix and adhesion-associated receptors. Architecture-associated response contrasts and ligand-ranking sensitivity analyses were retained as exploratory comparisons.

The analysis was used to prioritize candidate extracellular interactions and was not considered direct evidence of ligand availability, receptor activation, or functional signaling dependence.

S9. Quantitative fluorescence imaging and spatial analysis

Fluorescence images were analyzed using Fiji/ImageJ with custom macros to quantify nuclear spatial organization and cleaved caspase-3 (CC3) positivity.

Nuclear spatial organization. Nuclear reference coordinates were generated from DAPI fluorescence images using the ImageJ Find Maxima procedure and exported as X–Y coordinates. Spatial measurements were calculated using a custom ImageJ macro with an image calibration of 768.62 µm per 2,304 pixels (0.3336 µm/pixel).

For each nuclear maximum, Euclidean distances to all other detected nuclear maxima were calculated. The minimum distance was recorded as the nearest-neighbor distance in micrometers. Local nuclear density was quantified as the number of additional nuclear maxima within a 20-µm radius of each reference point.

Nuclear neighborhoods containing at least three additional maxima within this radius were classified as clustered, whereas those containing fewer than three were classified as dispersed. The reference maximum itself was excluded from the neighbor count.

Cleaved caspase-3 fluorescence analysis. For CC3 analysis, the original unprocessed CC3 fluorescence image and a spatially registered, binary thresholded CC3 mask were generated from the same optical plane. The mask represented CC3-positive pixels as white (intensity 255) and background pixels as black (intensity 0). Both images were spatially aligned with the DAPI-derived nuclear reference coordinates.

A circular region of interest (ROI) with a radius of 4 µm was centered on each nuclear maximum. ROI dimensions were calculated using the spatial calibration of the original image. Nuclear reference points for which the sampling ROI extended beyond the image boundary were flagged and excluded from CC3 analysis.

For valid ROIs, mean and maximum fluorescence intensities were measured from the original CC3 image. The percentage of ROI area occupied by CC3-positive pixels was calculated from the binary mask as:

CC3-positive area (%) = (mean binary-mask intensity / 255) × 100.

A nuclear reference point was classified as CC3-positive when at least 10% of its sampling ROI contained threshold-positive CC3 pixels.

Experimental image analysis. Spatial organization was evaluated in vehicle- and cisplatin-treated cultures from D425 and MED411, using five matched experiments per model. One spatially mapped image tile was analyzed per experiment and treatment condition.

The primary spatial endpoint was the percentage of nuclear maxima with at least three neighbors within 20 µm. Median nearest-neighbor distance and the percentage of maxima with no neighbors within 20 µm were recorded as complementary spatial measurements.

CC3 positivity was quantified in cisplatin-treated cultures and summarized separately for clustered and dispersed nuclear neighborhoods within each experiment, using only valid sampling ROIs.

The neighborhood classifications were operational measurements of local nuclear organization and were not considered direct measurements of cell–matrix adhesion or definitive assignments of laminar and nodular cell identity.

S10. Statistical analysis

**Statistical framework.** Statistical analyses were performed using R. Independent experimental units were defined according to the study design. For single-cell RNA sequencing, cells were considered observations within sequencing libraries; for bulk RNA sequencing, individual samples were the experimental units; for quantitative imaging, fields of view, regions of interest, and nuclei were nested within experimental replicates; and for *in vivo* studies, individual mice were the independent units.

Unless otherwise specified, hypothesis tests were two-sided. Individual experimental observations, effect sizes, and 95% confidence intervals were reported where applicable. Holm correction was applied within specified families of comparisons. Adjusted P values below 0.05 were considered statistically significant for the corresponding exploratory tests, with interpretation informed by effect sizes, sample sizes, and experimental consistency.

**Transcriptomic analyses.** Single-cell developmental-program distributions, HMC-associated transcriptional responses, and transcriptional remodeling were analyzed descriptively because each model-condition was represented by a single sequencing library. Spearman rank correlations and model-specific covariate-adjusted linear regressions were used to characterize developmental transcriptional associations and sensitivity to sequencing depth and cell-cycle-associated expression. Cell-level cross-validation and subsampling assessed internal stability rather than biological-replicate variability.

Preranked gene-set enrichment was performed using fgseaMultilevel, with Benjamini–Hochberg adjustment for multiple pathway comparisons within each model and gene-set collection. Enrichment P values and false discovery rates were interpreted as measures of enrichment within observed gene rankings rather than independent biological validation of HMC-associated transcriptional responses.

Bulk RNA-sequencing differential-expression statistics were obtained from the original *edgeR* analysis of D425 and MED411, each with three ECM-adherent and three suspension samples. Existing gene-level P values and false discovery rates were retained. Additional developmental reference-score comparisons were descriptive, without separate inferential testing.

Paired human primary–metastasis analyses used patients as independent observations (n = 8), with multiple metastatic samples averaged within patient. Patient-level developmental differences and Spearman associations were interpreted descriptively.

**ECM-associated morphology.** Morphological scoring included three recorded experimental replicates per model, each containing three fields of view. Field-level ordinal architecture scores were averaged within replicates before statistical comparison.

Differences across the four tumor models were evaluated using a Kruskal–Wallis statistic with a Monte Carlo permutation P value based on 9,999 permutations. Exploratory pairwise comparisons were performed using exact two-sided permutation tests of replicate mean differences, enumerating all 20 possible allocations for each three-versus-three comparison. P values for the six pairwise comparisons were adjusted using the Holm procedure. These analyses assumed independence of the recorded experimental replicates.

**Synaptophysin fluorescence**. For D425 and MED411, fluorescence measurements from nodular and laminar regions were averaged within each of four matched experiments. Within each model, nodular-minus-laminar experiment-level differences were analyzed using two-sided paired Student's t-tests.

Results were summarized as mean paired differences with 95% confidence intervals and individual experimental observations. P values were Holm-adjusted across the two models. No formal cross-model comparison of absolute fluorescence intensity was performed. Fluorescence values were analyzed in their recorded intensity units without an unverified common background subtraction.

**Chemotherapy-associated spatial organization and apoptosis.** Spatial organization was evaluated in five matched vehicle- and cisplatin-treated experiments per model. The primary endpoint was the proportion of nuclear maxima with at least three neighboring maxima within 20 µm. Treatment-associated differences were calculated within experiments as cisplatin minus vehicle and analyzed using two-sided paired Student's t-tests. Median nearest-neighbor distance was evaluated as a secondary endpoint, whereas the proportion of nuclei without neighbors within 20 µm was exploratory.

CC3 positivity was evaluated in cisplatin-treated cultures by comparing clustered and dispersed nuclear neighborhoods within each of five experiments per model. Experiment-level differences in the proportions of CC3-positive nuclei were analyzed using two-sided paired Student's t-tests.

Holm correction was applied across D425 and MED411 separately for each spatial or CC3 endpoint. Results were reported as mean paired differences, 95% confidence intervals, and individual experimental observations. Individual nuclei were not treated as independent biological replicates.

Because CC3 measurements were available only for cisplatin-treated cultures, these analyses evaluated differences in apoptosis-associated staining between nuclear neighborhoods under treatment rather than changes in CC3 positivity relative to untreated controls.

***In vivo* metastatic architecture.** Lesion-thickness distributions were compared among vehicle (n = 3 mice), cyclophosphamide (n = 4), and cisplatin (n = 4) groups. The primary endpoint was the fraction of classified lesions per mouse in the thicker-lesion category recorded as greater than four cell layers.

Global differences were evaluated using an exact permutation-based Kruskal–Wallis test, enumerating all 11,550 possible treatment allocations while preserving group sizes. Exploratory treatment-versus-vehicle comparisons used exact two-sided Wilcoxon rank-sum tests with Holm correction across the two drug comparisons.

Individual mouse proportions and their lesion-count denominators were reported. Absolute lesion counts were descriptive and were not treated as independent observations. A sensitivity analysis restricted to mice with at least 10 counted lesions was descriptive; all eligible mice were retained in the primary analysis.

Given the limited number of independent experiments in several analyses, statistical findings were interpreted alongside effect sizes, consistency across independent observations, and complementary biological evidence. Associations between metastatic architecture and treatment response were not considered sufficient to establish causal changes in developmental identity or adhesion-mediated chemotherapy resistance.

Computational reproducibility

Original sequencing data, published reference-gene memberships, sample metadata, frozen Williamson scores, developmental-scoring outputs, and derived analysis tables were retained with versioned computational scripts. Sensitivity analyses were performed without modifying the original scored datasets. Analysis-specific software packages and parameters are described above, and available session information was retained with computational outputs.

**Supplemental references**

1.	Williamson, D., et al., *Medulloblastoma group 3 and 4 tumors comprise a clinically and biologically significant expression continuum reflecting human cerebellar development.* Cell Reports, 2022. **40**(5): p. 111162.

2.	Joshi, P., et al., *Cell-state plasticity drives heterogeneity in Group 3/4 medulloblastoma.* bioRxiv, 2026: p. 2024.02.09.579680.

3.	Visvanathan, A., et al., *Early rhombic lip Protogenin(+ve) stem cells in a human-specific neurovascular niche initiate and maintain group 3 medulloblastoma.* Cell, 2024. **187**(17): p. 4733-4750 e26.

4.	Smith, K.S., et al., *Unified rhombic lip origins of group 3 and group 4 medulloblastoma.* Nature, 2022. **609**(7929): p. 1012-1020.

5.	Wang, X., et al., *Medulloblastoma subgroups remain stable across primary and metastatic compartments.* Acta Neuropathologica, 2015. **129**(3): p. 449-457.

6.	Browaeys, R., W. Saelens, and Y. Saeys, *NicheNet: modeling intercellular communication by linking ligands to target genes.* Nat Methods, 2020. **17**(2): p. 159-162.

**Supplemental figures**

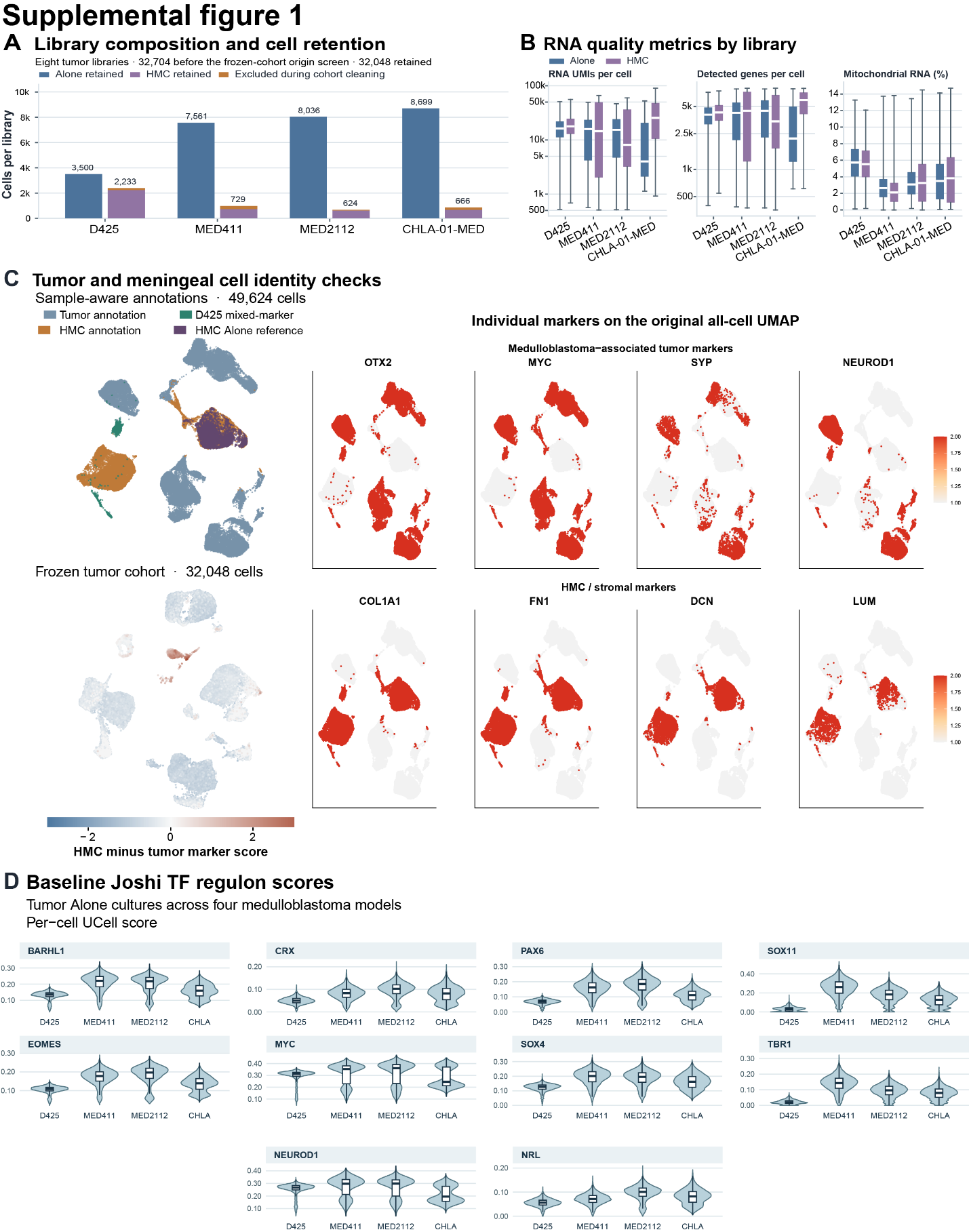

**Supplemental figure 1:** Single cell RNA sequencing quality control. A) Bar plots showing number of cells retained post library quality control clean up. B) Whisker-and-box plots showing quality control metrics per cell (RNA UMIs, total number of genes, mitochondrial RNA) for each tumor cell model before and after meningeal exposure. C) Uniform Manifold Approximation and Projection (UMAP) visualization of tumor and meningeal cells in single vs co-culture, depicting canonical markers used to identify tumor and meningeal stromal cells. D) Violin plots for each tumor cell model alone for Joshi Transcription Factor regulon scores of selected gene modules.

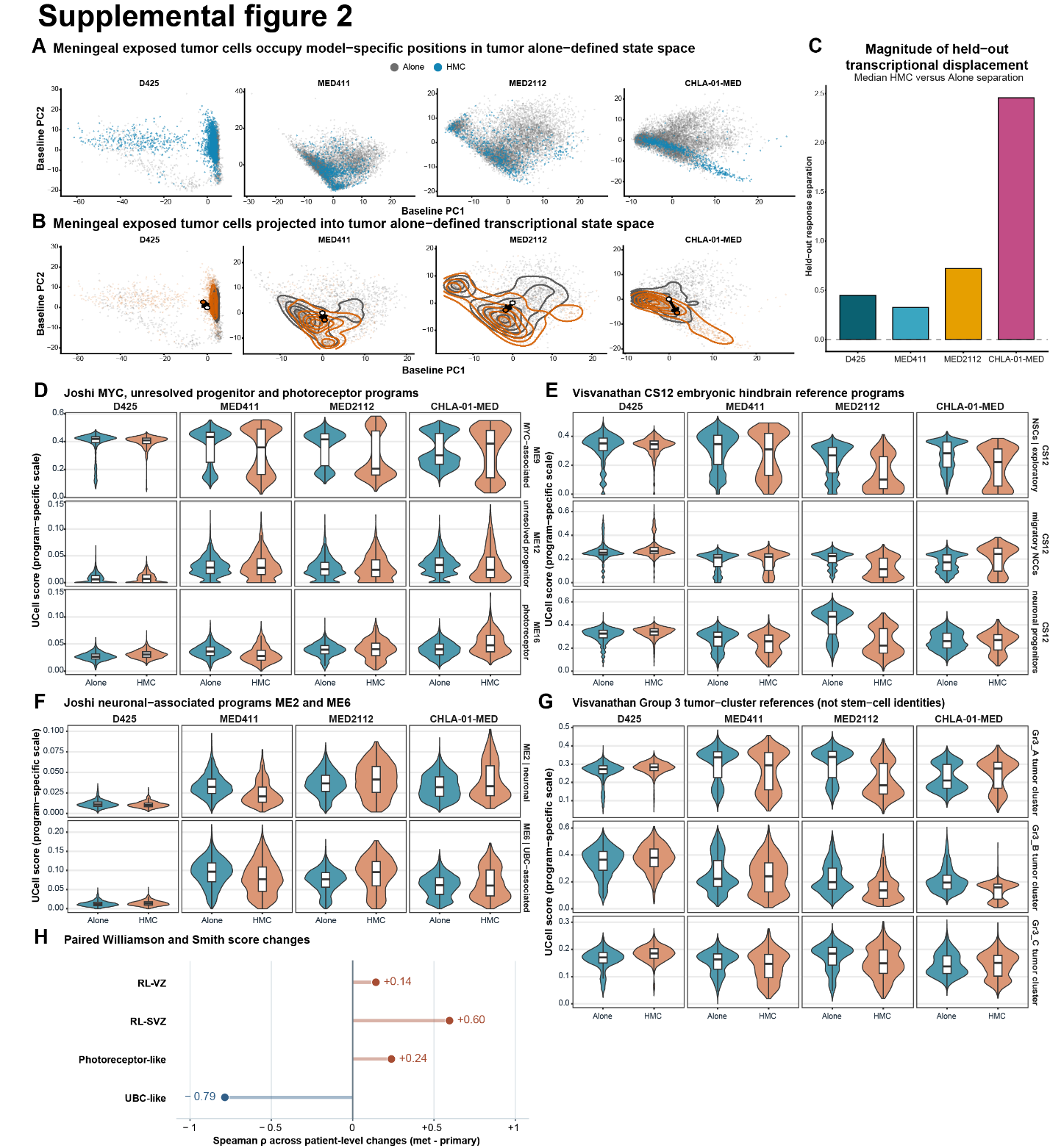

**Supplemental figure 2:** Meningeal-exposed tumor cells exhibit transcriptional shifts. A-B) PCA plot of tumor alone (grey) vs meningeal-exposed tumor cells (blue). Meningeal-exposed tumor cells are overlayed on the fixed tumor-alone transcriptional reference and transcriptional dispersion of tumor alone (black) vs meningeal-exposed tumor cells (orange) is shown. C) Bar plots for Held-out transcriptional analysis per model demonstrate transcriptional shifts between tumor alone vs meningeal-exposed tumor cells. D-G) Violin plots depicting gene module scores across all tumor models before and after meningeal exposure. Select signatures from Joshi and Visvanathan reference gene sets for human fetal cerebellar development and medulloblastoma are displayed. H) Lollipop plot depicting Spearman correlation values between patient-level changes in developmental program scores and Williamson Group3-Group4 continuum scores in matched primary-metastatic human medulloblastoma samples.

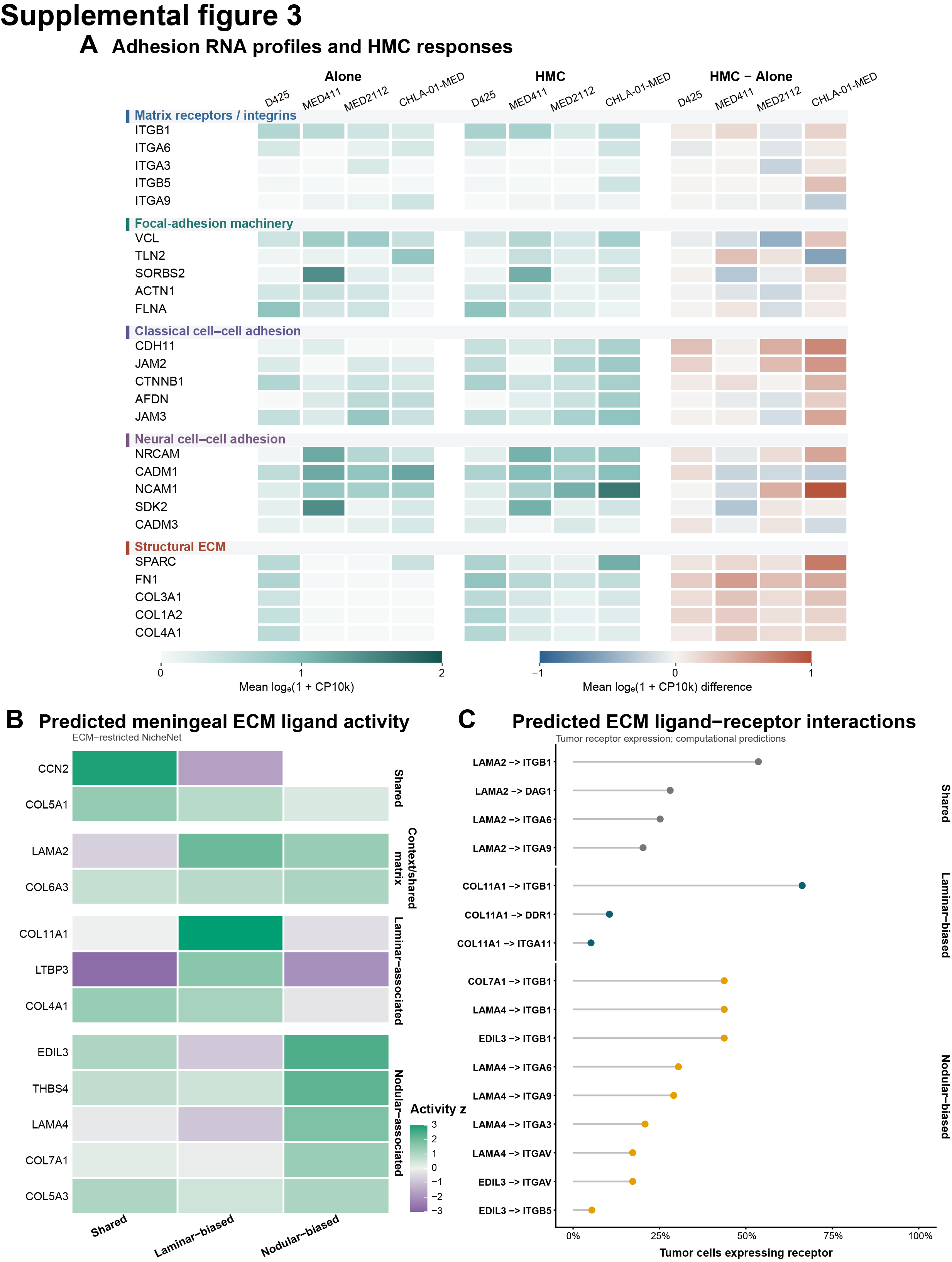

**Supplemental figure 3:** Adhesion programs favor cell-ECM and cell-cell interactions in laminar-biased and nodular-biased models, respectively. A) Heat map of transcriptionally derived adhesion molecules expressed across all tumor models, prioritized using *nichenetr* ligand-receptor interaction package. B) Heat map of predicted meningeal-derived ligands split by type of association and restricted to only ECM-related adhesion molecules. C) Lollipop plot showing percent of tumor cell receptor expression of selected predicted receptor-ligand pairs, split by type of architectural association.

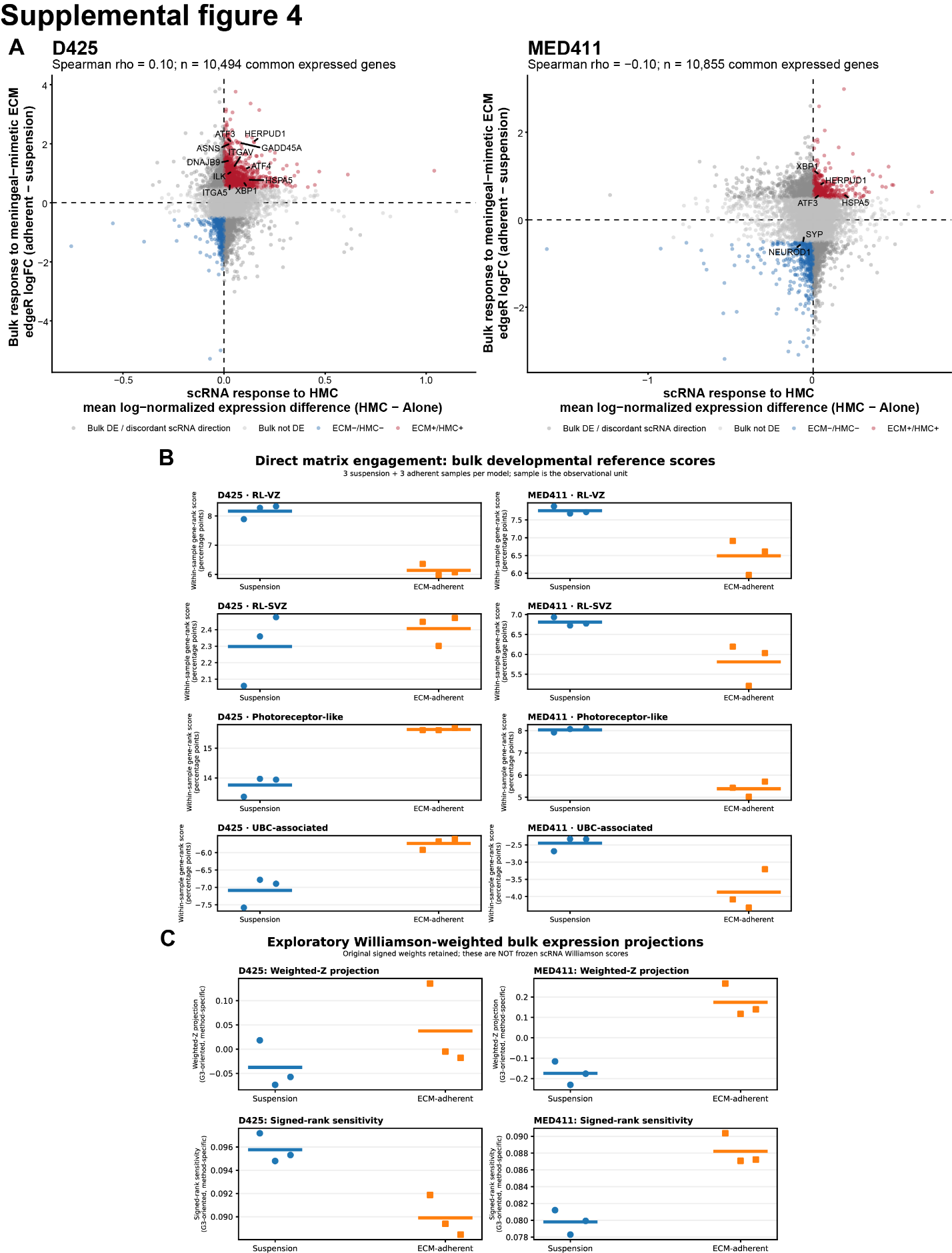

**Supplemental figure 4:** ECM adherence influences developmental-state shifts in medulloblastoma. A) Plot depicting concordance between single-cell and bulk RNA-seq responses to human meningeal cell (HMC) co-culture or HMC-derived ECM mimetic, respectively, in D425 and MED411 models. Each point represents a gene, genes colored in red signify an upregulation in the same direction in both datasets, while genes colored in blue signify a downregulation in both datasets. B) Scatterplot of bulk developmental scores of tumor cells in suspension versus adhered to a meningeal ECM mimetic, split by tumor model. Each point represents a bulk RNA-seq sample of an n of 3 per condition. C) Scatterplot of bulk medulloblastoma Williamson continuum score of tumor cells in suspension versus adhered to a meningeal ECM mimetic, split by tumor model. Each point represents a bulk RNA-seq sample of an n of 3 per condition.
